# A non-catalytic function of EXTL3 controls EXT1/EXT2 co-polymerase turnover and heparan sulfate chain length

**DOI:** 10.64898/2026.11.30.770317

**Authors:** Xiaolin Dong, Peng Zhao, Kaleigh E. Gosnell, Jack C. Moore, Digantkumar Chapla, Brady Kuelpman, Kelley W. Moremen, Lance Wells, Ryan J. Weiss

## Abstract

Heparan sulfate (HS) is a critical cell surface and extracellular matrix polysaccharide that regulates diverse physiological processes, including cell signaling, adhesion, and tissue morphogenesis. HS biosynthesis is catalyzed by a network of over 20 Golgi-localized enzymes, including exostosin-1 (EXT1) and exostosin-2 (EXT2), which form an obligate heterodimeric co-polymerase complex responsible for HS chain elongation. Heterozygous mutations in *EXT1* or *EXT2* cause the congenital skeletal disorder, Multiple Hereditary Exostoses (MHE), yet the mechanisms governing EXT1/EXT2 stability and function remain poorly characterized. To identify regulatory interactors, we performed co-immunopurification (co-IP) coupled with mass spectrometry of endogenous epitope-tagged EXT1 and EXT2 in engineered human chondrocytes. Unexpectedly, exostosin-like-3 (EXTL3), a glycosyltransferase that catalyzes the committed step of HS synthesis, emerged as the top interactor of the EXT1/EXT2 complex. Reciprocal immunopurification of EXTL3 recovered EXT1 and EXT2, and proximity ligation confirmed the complex in the Golgi. We further show that the extended coiled-coil stem domain of EXTL3, a type-II transmembrane protein, is both necessary and sufficient for its association with the EXT1/EXT2 complex. Functionally, while ablation of EXT1 or EXT2 had no significant effect on EXTL3 abundance and localization, knockout of EXTL3 markedly upregulated both EXT1 and EXT2 and significantly extended their half-lives, resulting in fewer but longer HS chains. Re-expression of the EXTL3 stem domain alone in *EXTL3^-/-^* cells restored EXT1/EXT2 to wild-type levels. Together, these findings establish EXTL3 as a non-catalytic negative regulator of EXT1/EXT2 stability, revealing a previously unrecognized regulatory axis that controls HS chain elongation.

**Significance:** Heparan sulfate is an essential cell surface polysaccharide with key roles in embryonic development, tissue homeostasis, and disease. Although the Golgi enzymes that assemble HS chains have long been identified, how cells regulate their stability and function remains poorly understood. Here we show that the HS initiation enzyme, EXTL3, physically associates with the EXT1/EXT2 co-polymerase complex, coupling the committed step of HS biosynthesis to synthesis of the disaccharide backbone. This interaction, mediated by the EXTL3 coiled-coil stem domain, promotes turnover of the co-polymerase. *EXTL3* knockout cells retain EXT1/EXT2 far longer and produce fewer but longer HS chains, and the stem domain alone is sufficient to restore normal levels, thus identifying enzyme turnover as a regulatory mechanism for HS chain elongation.

## Introduction

Heparan sulfate (HS) is a highly sulfated glycosaminoglycan (GAG) present on the cell surface and in the extracellular matrix of virtually all animal cells. The diverse polysaccharide structure and high overall negative charge of HS chains allow them to interact with a variety of extracellular ligands, including growth factors, morphogens, and cytokines, thereby impacting embryonic development and tissue homeostasis (1, 2). Disruption of HS biosynthesis or degradation contributes to several human diseases, such as cancer, neurodegenerative diseases, and rare inherited disorders, many of which lack therapeutic targets (3). Despite the importance of HS in development and disease, the molecular mechanisms governing its biosynthesis and function remain incompletely understood.

HS biosynthesis is a non-template-driven process involving more than 20 enzymes in the Golgi apparatus (Fig. 1*A*). First, a conserved tetrasaccharide linker (GlcA-Gal-Gal-Xyl) shared by HS and chondroitin/dermatan sulfate (CS/DS) GAG subtypes is assembled sequentially by XYLT1/2, B4GALT7, B3GALT6, and B3GAT3 at specific serine residues of a proteoglycan core protein. Exostosin-like 3 (EXTL3) then transfers the first *N*-acetylglucosamine (GlcNAc) to the linker to initiate the committed step of HS biosynthesis (4, 5). Next, exostosin-1 (EXT1) and exostosin-2 (EXT2), which form an obligate heterodimeric complex, elongate HS chains by adding D-glucuronic acid (GlcA) and GlcNAc disaccharide repeats (6–8). The growing chains subsequently undergo epimerization (GLCE) and *N*- and *O*-sulfation (NDSTs, HS2ST1, HS6STs, HS3STs) at specific sites, generating the structural diversity essential for HS function. Despite extensive characterization of the enzymatic machinery involved in HS assembly, the mechanisms regulating their activity, protein abundance, and turnover remain poorly understood. Notably, what determines HS chain length in a given cell remains unresolved, though EXT1/EXT2 abundance and activity are thought to be contributing factors.

**Figure 1.**
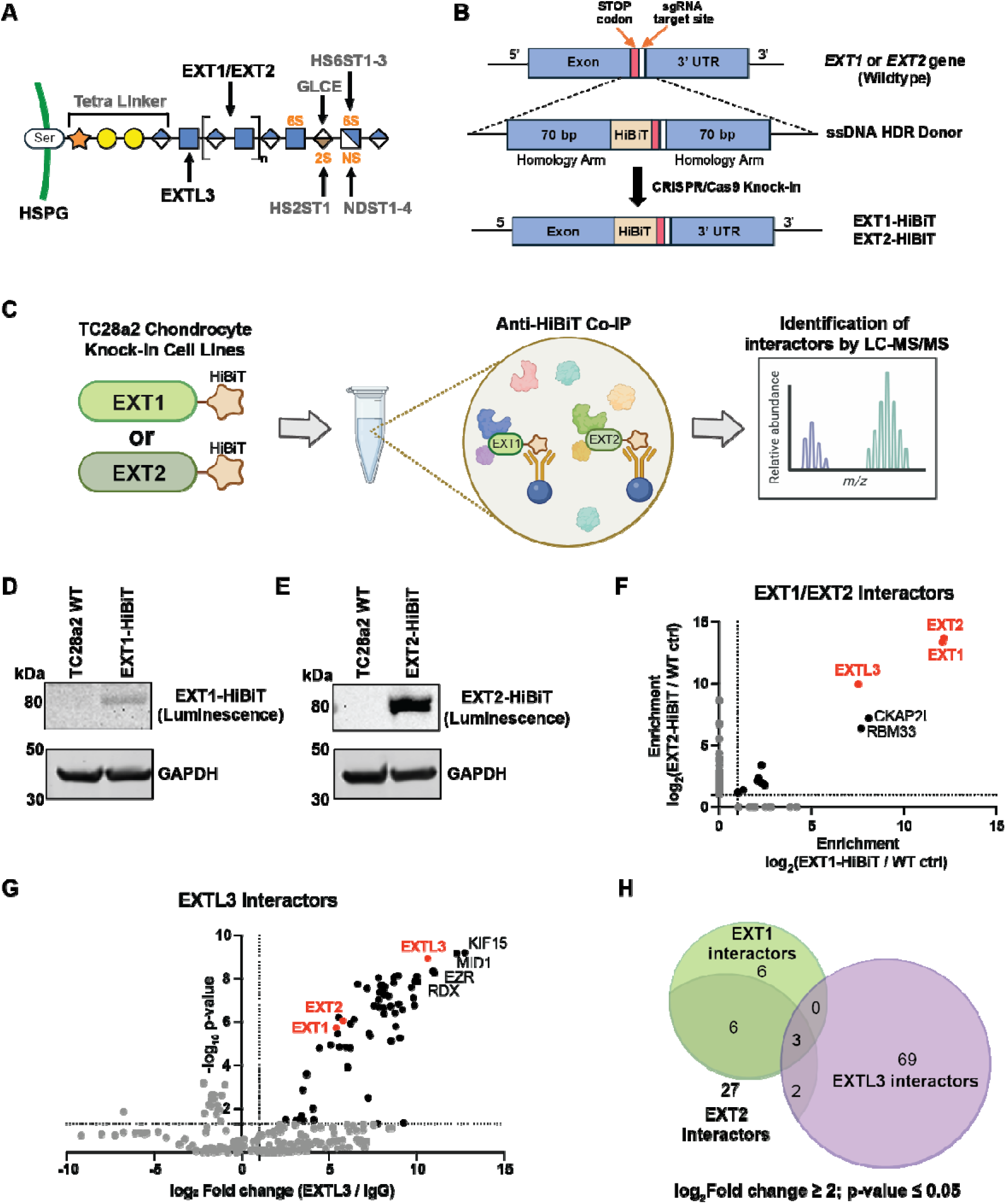
Co-IP proteomics experiments identify EXTL3 as an interactor with the EXT1/EXT2 co-polymerase complex. **(A)** Schematic representation of heparan sulfate (HS) biosynthesis. HS assembles while attached via a tetrasaccharide to a proteoglycan core protein (HSPG). EXLT3 initiates HS assembly via addition of GlcNAc, and EXT1/EXT2 elongates the chain prior to subsequent epimerization and sulfation by additional enzymes. (**B**) Diagram of CRISPR/Cas9-mediated integration of a HiBiT tag at the C-terminus of human *EXT1* or *EXT2*. (**C**) Co-IP and LC-MS/MS proteomics workflow for pulldown and interactome analysis of endogenously tagged EXT1-HiBiT and EXT2-HiBiT proteins from TC28a2 cell lines. (**D**-**E**) Luminescence western blots confirming expression of (**D**) EXT1-HiBiT and (**E**) EXT2-HiBiT with GAPDH as a loading control. (**F**) Co-IP enrichment analysis of EXT1 and EXT2 interactors in TC28a2 EXT1-HiBiT versus EXT2-HiBiT cell lines. Enrichment was calculated for each protein relative to protein abundance detected from untagged wild-type lysates incubated with the anti-HiBiT antibody. Black dots are proteins enriched with log_2_ fold change ≥ 2 and p-value ≤0.05 (n ≥ 3 biological replicates per genotype). (**G**) Volcano plot of EXTL3 interactors recovered by anti-EXTL3 co-IP in EXT1-HiBiT cells, relative to IgG control samples. Black dots are proteins enriched with log_2_ fold change ≥ 2 and p-value ≤0.05 (n ≥ 3 biological replicates per genotype). (**H**) Venn diagram summarizing the three co-IP datasets, including significantly enriched interactors for endogenous EXT1, EXT2, and EXTL3. Three top hits (EXT1, EXT2, and EXTL3) were shared across all three IP experiments. Uncropped western blot images are shown in the *SI Appendix*.

To explain the coordination and regulation of HS biosynthesis in the Golgi, Esko and Selleck proposed the “GAGosome” model, which hypothesized that formation of HS biosynthetic enzyme complexes via protein-protein interactions help coordinate and enhance HS assembly, thus controlling the sequence and structure of HS in a given cell (9). Consistent with this model, recent work has shown that the elongation enzyme, EXT2, may interact with NDST1 and increase its abundance and activity (10), and that the C5-epimerase (GLCE) interacts with HS2ST1 and controls its proper localization in the Golgi (11). Whether additional chaperones, scaffolding proteins, or interactors regulate EXT1/EXT2 function, stability, and/or turnover remains unknown. Given the role of the EXT1/EXT2 complex in HS assembly and disease states, such as the skeletal disorder Multiple Hereditary Exostoses (MHE) (12) and cancer (13, 14), identifying factors that physically associate with and regulate the EXT1/EXT2 complex will provide new insights on the regulation of HS synthesis and identify potential therapeutic targets for GAG-related disorders.

In this study, we generated EXT1/EXT2 epitope-tagged TC28a2 human chondrocytes via CRISPR/Cas9 gene editing and investigated the interactome of the EXT1/EXT2 complex using co-immunopurification coupled with mass spectrometry proteomics. Surprisingly, our studies revealed that EXTL3 associates with EXT1/EXT2 in the Golgi through its extended coiled-coil stem domain, and that loss of EXTL3 markedly stabilizes both enzymes and yields fewer but longer HS chains. These findings identify EXTL3 as a regulator of HS chain length acting through control of EXT1/EXT2 turnover, a non-canonical function separate from its glycosyltransferase activity in initiating HS biosynthesis. This work provides new insights into general mechanisms of HS assembly, thus further supporting the GAGosome hypothesis, as well as the disease pathogenesis of GAG-related disorders.

## Results

### Endogenous tagging and co-IP proteomics identify EXTL3 as an interactor with the EXT1/EXT2 complex

To identify potential interactors of EXT1 and EXT2, we reasoned that potential binding partners of the EXT1/EXT2 complex could be elucidated using co-immunopurification (co-IP) coupled with mass spectrometry proteomics. Due to the lack of effective antibodies against EXT1 and EXT2 for IP, we utilized CRISPR/Cas9 editing to insert a small pro-luminescent peptide, HiBiT, at the C-termini of *EXT1* or *EXT2* to generate endogenously-tagged clonal cell lines (Fig. 1*B*). Despite heterozygous insertion (*SI Appendix*, Fig. S1*A*), the HiBiT-tagged fusion protein provided robust and sensitive detection of endogenous EXT1 or EXT2 by luminescent blotting (Fig. 1*D-E*) and direct luminescence measurement in cell lysate (*SI Appendix*, Fig. S1*B*), which was sensitive to siRNA-mediated silencing (*SI Appendix*, Fig. S1*C-D*). Confocal microscopy confirmed that C-terminal HiBiT tagging did not disrupt the normal Golgi localization of EXT1 and EXT2 (*SI Appendix*, Fig. S1*E*). These validated cell lines established a sensitive and versatile platform for mapping the endogenous EXT1/EXT2 interactome.

To identify interacting proteins with the EXT1/EXT2 complex, we pulled down EXT1 and EXT2 using an anti-HiBiT antibody from TC28a2 EXT1-HiBiT and EXT2-HiBiT cell lysates, respectively, and performed quantitative LC-MS/MS proteomics compared to untagged TC28a2 wild-type lysate as an IP control (Fig. 1*C*). These experiments revealed strong enrichment of EXT1 and EXT2 in both EXT1-HiBiT and EXT2-HiBiT cell lines (Fig. 1*F*), consistent with their known physical association as a heterodimer (7, 8) thus validating the experimental approach. Interestingly, EXTL3, a Golgi-resident glycosyltransferase critical for HS chain initiation (4, 5), emerged as a top hit shared across both cell lines (Fig. 1*F*). To determine whether this association extended to the EXTL3 interactome, we performed co-IP experiments for endogenous EXTL3 using a commercial EXTL3 antibody followed by LC/MS analysis in the EXT1-HiBiT cell line, which confirmed robust enrichment of EXTL3 alongside EXT1 and EXT2 (Fig. 1*G*). When comparing across all three co-IP results, we identified 15 significant interactors of EXT1, 38 of EXT2, and 74 of EXTL3, with only three overlapping proteins across all three datasets: EXT1, EXT2, and EXTL3 (Fig. 1*H*).

To orthogonally validate the EXT1/EXT2/EXTL3 interaction identified by LC-MS/MS, we next performed co-IP pulldowns of endogenous proteins followed by western blot analysis in TC28a2 cells. Immunopurification with the HiBiT antibody enriched endogenous EXTL3 from both EXT1-HiBiT and EXT2-HiBiT lines, with untagged wild-type cells serving as a negative control (Fig. 2*A*). Reciprocal pulldowns using two independent commercial anti-EXTL3 antibodies co-immunopurified both EXT1-HiBiT and EXT2-HiBiT, with IgG IP serving as a negative control (Fig. 2*B*). To assess whether this association is restricted to chondrocytes, we also generated a clonal HeLa EXT1-HiBiT knock-in cell line (*SI Appendix*, Fig. S2*A-B*), in which HiBiT co-IP experiments likewise recovered endogenous EXT2 and EXTL3 (*SI Appendix*, Fig. S*2C*). The EXT1/EXT2/EXTL3 interaction was further confirmed by co-overexpression of EXT1-FLAG, EXT2-FLAG, and EXTL3 in HEK293F cells followed by anti-FLAG immunopurification (*SI Appendix*, Fig. S2*D-E*). Together, these validation experiments confirmed the interaction of EXTL3 with EXT1/EXT2 across a diverse set of human cell lines.

**Figure 2.**
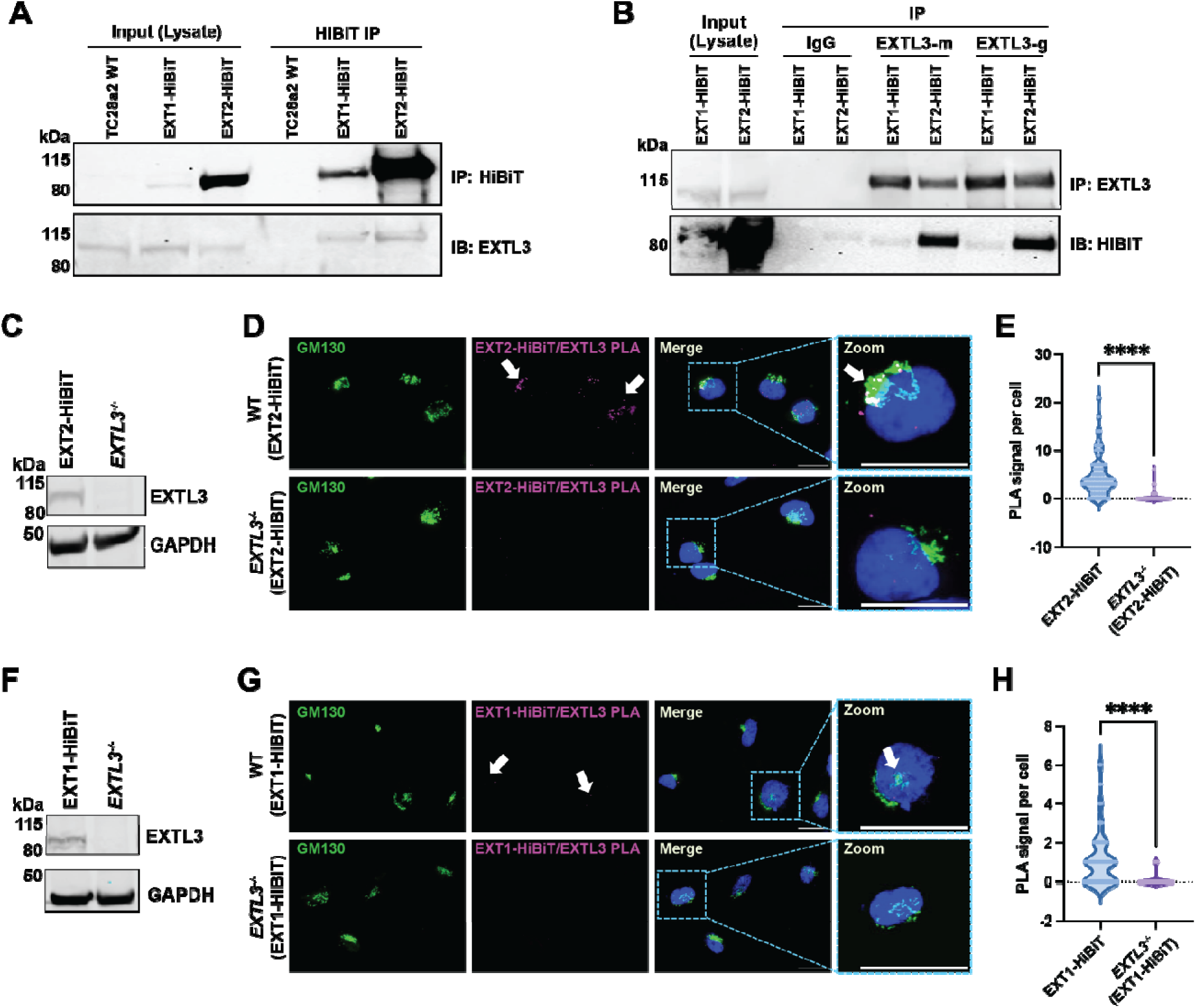
EXT1/EXT2 and EXTL3 associate in the Golgi apparatus. **(A)** Western blot validation of co-IP pulldown of endogenous EXTL3 upon immunopurification of EXT1-HiBiT or EXT2-HiBiT, respectively. Untagged wild-type cells, negative control. (**B**) Reciprocal co-IP pulldown of endogenous EXTL3 in TC28a2 EXT1-HiBiT and EXT2-HiBiT cell lines using two independent commercial anti-EXTL3 antibodies (EXTL3-m and EXTL3-g) recovers EXT1-HiBiT and EXT2-HiBiT. IgG was used as a negative IP control. (**C**) Immunoblot validation of EXTL3 knockout in the EXT2-HiBiT cells. GAPDH was used as a loading control. (**D**) Representative proximity ligation assay (PLA) immunofluorescence images and (**E**) quantification confirming *in situ* proximity between endogenous EXTL3 and EXT2-HiBiT in TC28a2 cells. (**F**) Immunoblot validation of EXTL3 knockout in the EXT1-HiBiT cells. (G) Representative proximity ligation assay (PLA) immunofluorescence images and (H) quantification confirming in situ proximity between endogenous EXTL3 and EXT1-HiBiT in TC28a2 cells. PLA puncta, magenta; GM130 (Golgi marker), green; DAPI nuclear stain, blue. The corresponding EXTL3 knockout lines served as PLA negative controls. The scale bars represent 20 µm. Data are shown as mean ± SD (n = 50-70 cells from three independent biological replicates). p-values were determined by one-way ANOVA with Tukey post-test (F, H), with **** p < 0.0001. Uncropped western blot images are shown in the *SI Appendix*.

### EXTL3 associates with EXT1/EXT2 in the Golgi

Next, we investigated whether the EXT1/EXT2/EXTL3 complex is present within the Golgi in TC28a2 cells using proximity ligation assays (PLA), which enable sensitive *in situ* detection of protein-protein associations within a ∼40 nm distance (15). To provide a negative control for these experiments, we generated *EXTL3^-/-^* lines in EXT1- and EXT2-HiBiT cell lines and confirmed loss of EXTL3 protein by Western blot (Fig. 2*C,F*) and Sanger sequencing (*SI Appendix*, Fig. S3*A*-*B*). A specific PLA signal indicative of proximity between endogenous EXTL3 and both EXT2-HiBiT (Fig. 2*D*-*E*) and EXT1-HiBiT (Fig. 2*G*-*H*) was observed, and the PLA signal was largely abolished upon EXTL3 knockout. Puncta were concentrated in the perinuclear region and overlapped with the cis-Golgi marker GM130, consistent with Golgi localization of the complex. We observed lower PLA signal for EXT1 compared to EXT2, consistent with the lower abundance of the EXT1-HiBiT-tagged protein in TC28a2 cells (Fig. 1*D*-*E*). In summary, these data identified EXTL3 as a binding partner for EXT1/EXT2 and confirmed complex localization within the Golgi in human chondrocytes.

### The EXTL3 coiled-coil stem domain is necessary and sufficient for the interaction with the EXT1/EXT2 co-polymerase complex

To determine whether a specific domain of EXTL3 mediates complex formation with EXT1/EXT2, we performed domain-swapping experiments using chimeric constructs that were designed to express full length or a small library of chimeric human EXTL3 proteins in *EXTL3^-/-^* cells in the TC28a2 EXT1-HiBiT and EXT2-HiBiT cell lines (Fig. 3*A*). The EXTL3 protein sequence was divided into three segments for chimeric protein expression: the N-terminal cytoplasmic and transmembrane (TM) domains (residues 1-61 aa), the coiled-coil stem domain (residues 62-150 aa), and the luminal globular domain (residues 151-919 aa) (Fig. 3*A*). Full length EXTL3 served as a positive control (construct 1), and FLAG-tagged human MAN2A1, a resident Golgi mannosidase involved in *N*-glycan biosynthesis (16, 17), was utilized as a negative control (construct 4). We first substituted the EXTL3 TM domain with the TM of MAN2A1 (construct 2), replaced the luminal EXTL3 globular domain with GFP-FLAG (construct 3), or exchanged both domains leaving the EXTL3 stem domain (SD) intact (construct 6). Upon transfection into *EXTL3*^-/-^ cells, confocal microscopy confirmed that full length EXTL3 and MAN2A1, as well as all EXTL3 chimeras, localized at least partially to the Golgi (*SI Appendix*, Fig. S4*A*), indicating that the constructs reached the proper cellular compartment. Interestingly, all EXTL3 chimeras pulled down endogenous EXT1 (Fig. 3*B*) and EXT2 (*SI Appendix*, Fig. S4*B*), as measured by Western blot, indicating that the N-terminal transmembrane and C-terminal globular domains were not required for complex formation. Notably, the EXTL3 stem domain alone (constructs 5-6) was sufficient to mediate the EXT1/EXT2 interaction.

**Figure 3.**
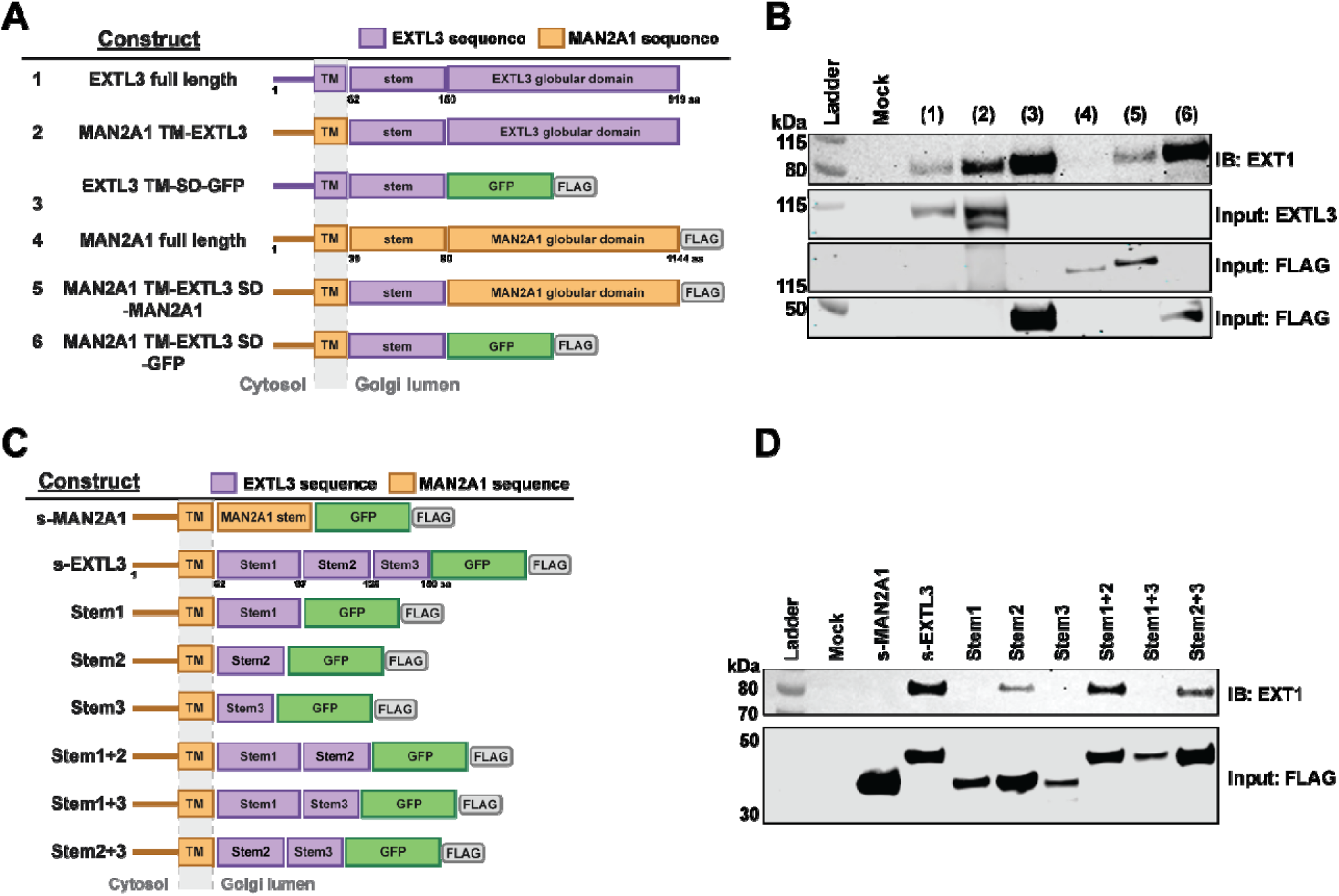
The EXTL3 coiled-coil stem domain is necessary and sufficient to pulldown EXT1/EXT2. (**A**) Design of EXTL3 chimeric constructs: (1) full-length human EXTL3; (2) EXTL3 luminal globular domain with human MAN2A1 cytoplasmic tail and transmembrane (TM) domain; (3) EXTL3 with its globular domain replaced by GFP-FLAG; (4) full-length human MAN2A1-FLAG; (5) MAN2A1-FLAG with EXTL3 stem region (SD); (6) EXTL3 with MAN2A1 TM domain and GFP-FLAG luminal domain (s-EXTL3). EXTL3 amino acid residues 1-61 (N-terminal cytoplasmic tail and TM), 62-150 (coiled-coil stem), and 151-919 (luminal globular domain) are indicated. MAN2A1 residues 1-39 (N-terminal cytoplasmic tail and TM), 40-80(alpha-helical stem), and 81-1144 (luminal globular domain) are indicated. (**B**) Co-IP and immunoblot analysis of EXT1-HiBiT pulldown by each construct. Input is included to confirm protein expression. (**C**) Design of EXTL3 stem domain truncation constructs. Construct 6 (s-EXTL3) served as a positive control; the corresponding MAN2A1 stem chimera (s-MAN2A1) served as a negative control. The EXTL3 stem was divided into Stem1 (residues 62-97), Stem2 (residues 98-126), and Stem3 (residues 127-150), fused individually or in pairwise combination to the MAN2A1 TM anchor and GFP-FLAG. (**D**) Anti-FLAG co-immunopurification and immunoblot for EXT1-HiBiT following transfection of the chimeric constructs into *EXTL3*^-/-^ EXT1-HiBiT cells. Corresponding EXT2 data are provided in *SI Appendix*, Fig. S4*B-C*. Uncropped western blot images are shown in the *SI Appendix*.

To further investigate this finding, we next parsed the EXTL3 stem region (residues 62-150 aa) into three sequential sub-segments: Stem1 (residues 62-97 aa), Stem2 (residues 98-126 aa), and Stem3 (residues 127-150 aa). These were fused individually or in pairwise combination with the MAN2A1 TM anchor and a C-terminal GFP-FLAG sequence (Fig. 3*C*). Mock transfected cells and a construct containing the MAN2A1 stem (SD-MAN2A1) served as negative controls, while the full-length stem chimera (SD-EXTL3, construct 6) served as a positive control. FLAG co-IP from the respective overexpression cell lysates followed by EXT1-HiBiT luminescent blotting revealed that Stem2 alone was sufficient to recover EXT1 and EXT2, whereas Stem1 and Stem3 alone were not (Fig. 3*D*; *SI Appendix*, Fig. S4*C*). All Stem2-containing combinations recovered EXT1/EXT2, whereas Stem1+3 did not, identifying a sub-segment of the EXTL3 stem (residues 98-126) as both necessary and sufficient for complex formation with EXT1/EXT2.

### EXTL3 negatively regulates EXT1/EXT2 protein turnover

To examine the functional relationship of the interaction between EXT1/EXT2 and EXTL3 *in cellulo*, we generated individual knockout lines for each gene in TC28a2 cells using CRISPR/Cas9 with confirmation by Sanger sequencing (*SI Appendix*, Fig. S3*C-E*). Strikingly, knockout of *EXTL3* in EXT1-HiBiT and EXT2-HiBiT cell lines significantly increased EXT1 and EXT2 protein abundance, respectively, compared to non-targeting control cells (Fig. 4*A*). To exclude an artifact of the HiBiT tag and confirm these observations, we also knocked out *EXTL3* in the parental TC28a2 wild-type line, which also showed a significant increase in EXT2 protein levels (*SI Appendix*, Fig. S5*A*). In contrast, neither *EXT1^-/-^* nor *EXT2^-/-^* knockout lines exhibited altered EXTL3 abundance (Fig. 4*B*), suggesting that EXTL3 negatively regulated EXT1/EXT2 protein abundance in a unidirectional manner. Next, we examined whether the cellular sub-localization of EXT1/EXT2 or EXTL3 were altered in the panel of EXT knockout cell lines via confocal microscopy. Interestingly, all EXT knockout lines showed clear Golgi co-localization (GM130) for EXT1, EXT2, and EXTL3, respectively, similar to the parental TC28a2 wild-type lines (*SI Appendix*, Fig. S5*C-H*). Overall, these data indicated that loss of EXTL3 enhanced EXT1/EXT2 abundance without altering their cellular localization.

**Figure 4.**
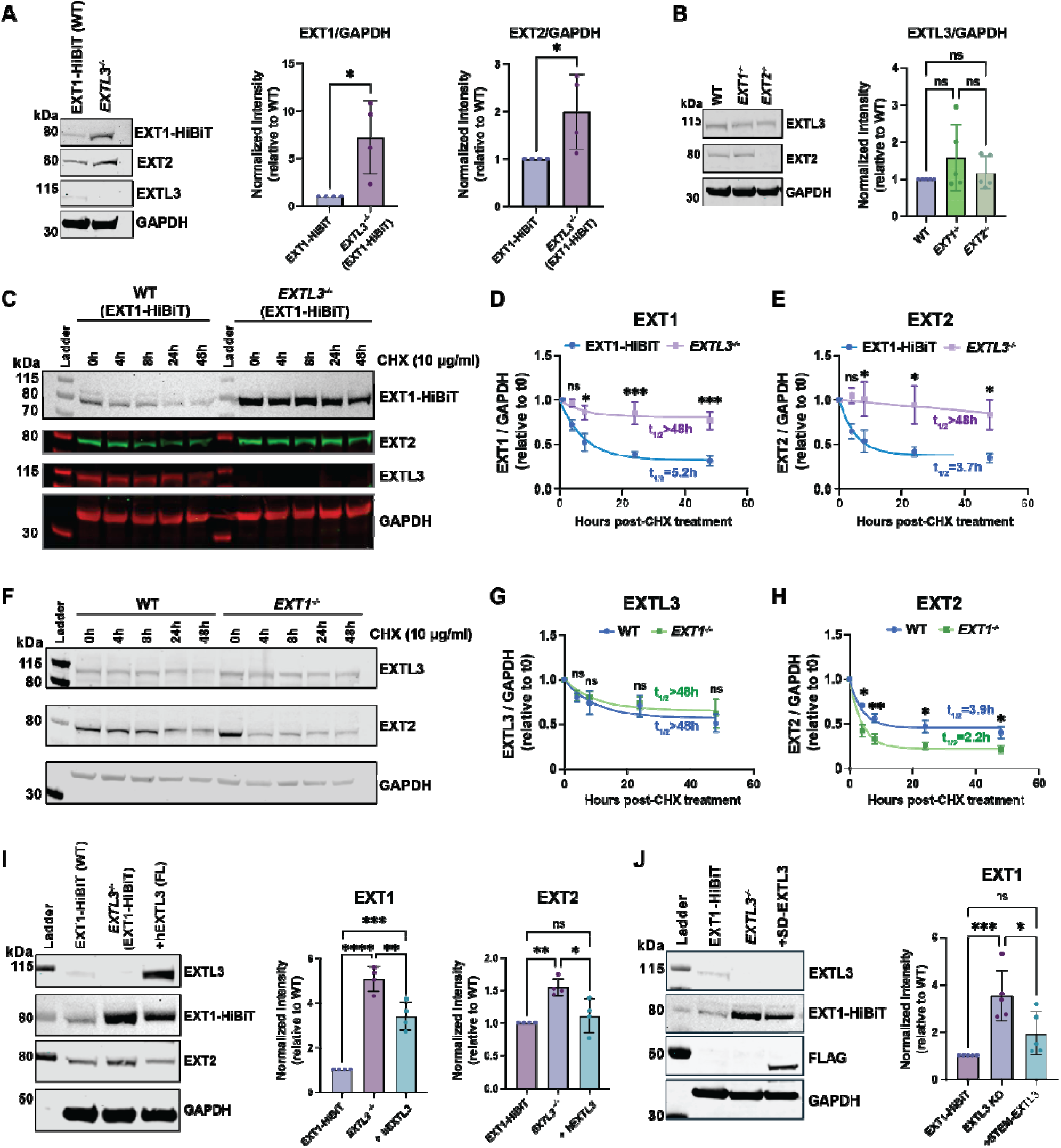
EXTL3 negatively regulates EXT1/EXT2 protein turnover. (**A**) Immunoblot and quantification of EXT1 and EXT2 protein expression in TC28a2 wild-type and *EXTL3^-/-^* EXT1-HiBiT cells. (**B**) Immunoblot and quantification of EXTL3 in TC28a2 wild-type, *EXT1^-/-^*, and *EXT2^-/-^* cell lines. (**C**-**E**) Cycloheximide (CHX) chase assays in EXT1-HiBiT wild-type and *EXTL3^-/-^* cells treated with CHX (10 μg/mL) for 0, 4, 8, 24, and 48 hours. Representative immunoblots (**C**) and quantification of EXT1 (**D**) and EXT2 (**E**) were normalized to GAPDH and expressed relative to t = 0. (**F**-**H**) CHX (10 μg/mL) chase assays in TC28a2 wild-type and *EXT1^-/-^* cells. Representative immunoblots (**F**) and quantification of EXTL3 (**G**) and EXT2 (H) protein levels were normalized to GAPDH and the protein level relative to t = 0. Half-lives (t_1/2_) were derived by one-phase exponential decay. Proteins that did not decline by 50% within the 48-h chase were reported as t_1/2_ > 48 h. (**I**) Luminescence Western blot and quantification of EXT1 and EXT2 protein levels in EXT1-HiBiT wild-type, *EXTL3^-/-^*, and *EXTL3^-/-^* cells transiently transfected with full-length human EXTL3 (+hEXTL3). (**J**) Immunoblot and quantification of EXT1 protein levels in EXT1-HiBiT wild-type, *EXTL3^-/-^*, and *EXTL3^-/-^* cells transiently overexpressing the chimeric EXTL3 stem domain (s-EXTL3). Data are shown as mean ± SD from n ≥ 3 independent experiments. Statistical tests are shown as ns (not significant); *p < 0.05; **p < 0.01; ***p < 0.001; ****p < 0.0001. Uncropped western blot images are shown in the *SI Appendix*.

To determine whether the observed increased abundance of EXT1 and EXT2 reflected altered protein turnover, we performed cycloheximide (CHX) chase assays in wild-type and knockout cell lines and measured protein abundance up to 48 hours post-CHX treatment. In TC28a2 EXT1-HiBiT cells, endogenous EXT1 and EXT2 exhibited half-lives of ∼5.2 and ∼3.7 hours, respectively (Fig. 4*C-E*). Strikingly, the half-life of both proteins increased to >48 hours in *EXTL3^-/-^* cells treated with CHX (Fig. 4*D*-*E*). Conversely, genetic ablation of *EXT1* did not affect EXTL3 stability (Fig. 4*F*-*G*). Consistent with previous reports that EXT1 and EXT2 mutually contribute to each other’s stability (6–8), knockout of *EXT1* reduced the half-life of EXT2 from 3.9 h to 2.2 h (Fig. 4*F*,*H*). Thus, these results revealed that EXT1 and EXT2 reciprocally stabilize one another, whereas EXTL3 promoted EXT1/EXT2 turnover. To confirm that these effects were attributable to EXTL3 rather than clonal artifacts, we transiently re-expressed full-length human EXTL3 in *EXTL3^-/-^* knockout lines, which significantly decreased both EXT1 and EXT2 (Fig. 4*I*; *SI Appendix*, Fig. S5*B*) protein levels toward wild-type control levels. Finally, we transfected the MAN2A1-EXTL3 chimeric construct containing the EXTL3 stem domain (s-EXTL3, Fig. 3*C*) into *EXTL3^-/-^* cells and observed similar restoration of EXT1 and EXT2 protein levels towards wild-type, thus highlighting that the EXTL3 stem domain alone was sufficient to restore EXT1/EXT2 steady state levels (Fig. 4*J*; SI Appendix, Fig. S5*B*).

We next sought to gain insight into the degradation pathway of the EXT1/EXT2 complex, apparently driven by association with EXTL3. Notably, gene ontology (GO) analysis of the EXTL3 interactome proteomics results (Fig. 1*G*) identified positive regulation of early endosome to late endosome transport among the enriched GO terms (*SI Appendix*, Fig. S6*A*), suggesting potential involvement of the proteasomal or endo-lysosomal catabolic pathways. To investigate this further, cells were treated with CHX alone or in combination with the proteasome inhibitor MG132 or the lysosomal inhibitor bafilomycin A1 (*SI Appendix*, Fig. S6*B*). MG132 did not alter the CHX-induced loss of EXT1, EXT2, or EXTL3, whereas bafilomycin A1 partially restored the levels of all three proteins (*SI Appendix*, Fig. S6*B*-*E*), indicating that these enzymes are degraded at least partially via the endo-lysosomal pathway in these cells. Together, these data establish EXTL3 as a negative regulator of EXT1/EXT2 protein turnover.

### EXTL3 regulates EXT1/EXT2-mediated HS polymerization and chain length

Having established that EXTL3 negatively regulates EXT1 and EXT2 protein turnover, we next investigated the functional consequences of this interaction for HS biosynthesis. Consistent with the essential roles of EXT1 and EXT2 in HS polymerization, flow cytometry experiments in TC28a2 cells using the HS-specific 10E4 antibody showed near-complete loss of cell-surface HS in both *EXT1^-/-^* and *EXT2^-/-^* cell lines (Fig. 5*A*). Intriguingly, *EXTL3^-/-^* cells retained ∼10% of the wild-type 10E4 binding signal, indicating that HS biosynthesis was strongly reduced but not fully abolished in the absence of EXTL3. While this reduction occurred despite elevated EXT1 and EXT2 protein levels in these cells (Fig. 4*A*), the 10E4 binding results suggested that increased polymerase levels only partially compensate for impaired HS chain initiation.

**Figure 5.**
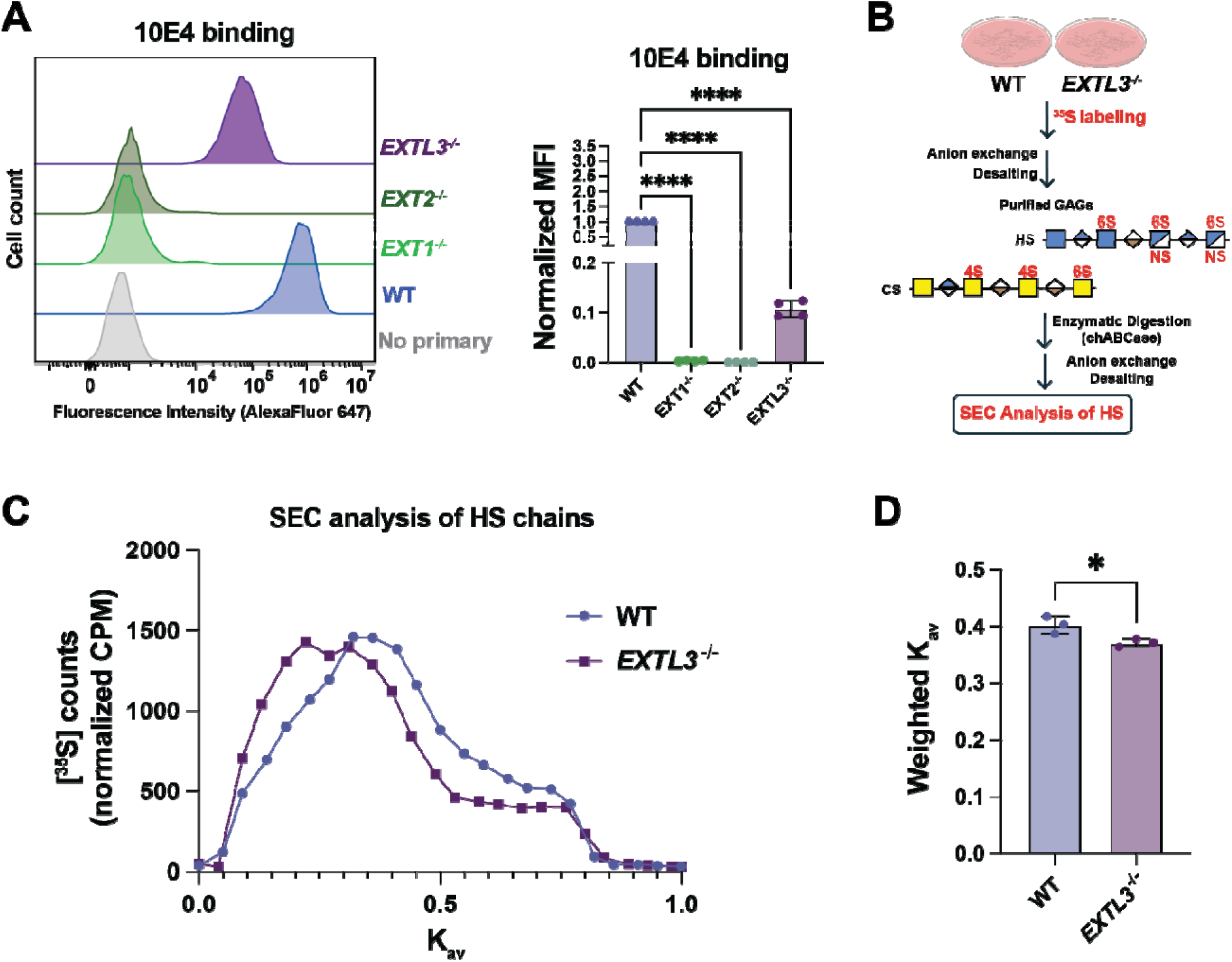
*EXTL3* knockout cells exhibit fewer and longer HS chains. (**A**) Flow cytometry analysis of cell-surface HS detected using the 10E4 antibody in TC28a2 wild-type, *EXT1^-/-^*, *EXT2^-/-^*, and *EXTL3^-/-^* cells. Representative histograms (left) and quantification of median fluorescence intensity (MFI) normalized to wild-type (right) are shown (note segmented y-axis). (**B**) Schematic of ^35^S radiolabeling and HS purification workflow. (**C**) Size exclusion (SEC) elution profiles of [^35^S]-labeled HS from wild-type and *EXTL3^-/-^* cells, expressed as normalized total counts collected per fraction. Lower K_av_ corresponds to larger species. (**D**) Weighted K_av_ derived from the profiles in C. Data are shown as mean ± SD from n ≥ 3 independent experiments. Statistical tests are shown as *p < 0.05; ****p < 0.0001.

Since HS and CS/DS chains are assembled on a shared tetrasaccharide linker (18), we next asked whether loss of EXTL3 skews the biosynthesis ratio between the two GAG biosynthetic pathways. Using antibodies that detect either neoepitopes generated upon lyase digestion (3G10 for HS stubs, 2B6 for CS/DS stubs) or intact sulfated chains (10E4 for *N*-sulfated HS, CS-56 for 4-*O*/6-*O*-sulfated CS) (*SI Appendix*, Fig. S7*A*), we observed that the binding of both HS-specific antibodies was significantly reduced in *EXTL3^-/-^* cells, whereas both CS readouts were markedly increased (*SI Appendix*, Fig. S7*B*). The observed reduction in 3G10 signal and concurrent increase in CS56 and 2B6 binding indicated that fewer HS chains, and more CS polysaccharides, were assembled on the GAG linker regions attached to serine residues of core proteoglycans. Altogether, these results mirror similar work in primary *Ext1* knockout chondrocytes, where CS assembly also reciprocally increased (19).

Finally, we asked whether the prolonged half-life of EXT1/EXT2 impacted the chain length of the residual HS chains detected in *EXTL3*-deficient cells (Fig. 5*A*). Wild-type and *EXTL3^-/-^* cells were metabolically labeled with [³ S] sulfate, and radiolabeled GAGs were purified by anion-exchange chromatography, digested with chondroitinase ABC to remove CS, and HS chains were analyzed by size-exclusion chromatography (Fig. 5*B*). Interestingly, radiolabeled cell surface HS isolated from *EXTL3^-/-^* cells eluted at a lower K_av_ than WT (Fig. 5*C*), corresponding to larger chains (∼76 kDa in KO, ∼50 kDa for WT), and the weighted K_av_ calculated using the entire profile was significantly reduced in *EXTL3^-/-^* (Fig. 5*D*). Thus, loss of EXTL3 results in the production of fewer but longer HS chains. Altogether, these findings establish a previously unrecognized non-catalytic function of EXTL3 beyond its role as an initiator of HS assembly to control EXT1/EXT2 co-polymerase turnover and HS chain length.

## Discussion

HS biosynthesis requires the coordination and interaction of multiple enzymes that initiate, elongate, and modify the extended polysaccharide chain. Despite the biological and clinical significance of the EXT1/EXT2 polymerase, the mechanisms regulating their stability and function remain poorly understood. Here, we identified EXTL3 as an interacting partner of the EXT1/EXT2 complex and discovered that EXTL3 promotes EXT1/EXT2 turnover. EXTL3 ablation increased EXT1 and EXT2 abundance and half-life, yielding fewer but longer HS chains in human chondrocytes. Together, these findings suggest that EXTL3 influences HS chain elongation by regulating EXT1/EXT2 co-polymerase turnover, in addition to its established catalytic role in HS chain initiation.

The “GAGosome” concept originally proposed by Esko and Selleck (9) suggested that GAG biosynthetic enzymes associate to coordinate HS/CS assembly. Supporting evidence for this hypothesis have subsequently emerged, including the observed interaction between the C5-epimerase (GLCE) and HS2ST1 (11), CHSY/CHPF complex formation for CS polymerization (20, 21), and the regulation of NDST1 expression and activity by EXT1/EXT2 in HS sulfation (10). Interestingly, both EXT1 and EXT2 were previously detected in a proteomics analysis of recombinantly produced EXTL3 for cryo-EM studies, but this finding was interpreted at the time as contaminants based on their low abundance (5). A more recent study also reported residual GlcA activity in EXTL3 in vitro reactions and ruled out EXT1/EXT2 contamination given the purity of their protein preparations (18). Our findings presented here provide biochemical and cellular evidence supporting a physical association between EXTL3 and EXT1/EXT2. This interaction extends the proposed coordination of HS biosynthetic enzymes to the initiation and elongation machinery and raises the possibility that enzyme-enzyme interactions also contribute to the regulation of co-polymerase stability during HS assembly in the Golgi.

Our domain swapping experiments implicated the EXTL3 coiled-coil stem region as both necessary and sufficient to pull down the EXT1/EXT2 co-polymerase complex (Fig. 3). Notably, this flexible coiled-coil stalk tethers the luminal catalytic domain of EXTL3 to the Golgi membrane and is substantially longer and diverges in sequence and structural rigidity from the stem regions of other human exostosin family members (22). Stem domain truncation analysis identified amino acid residues 98-126 of EXTL3 as a region necessary and sufficient for the interaction with EXT1/EXT2 (Fig. 3*C-D*). Surprisingly, replacement of the EXTL3 transmembrane domain or globular domain did not disrupt this interaction, suggesting that normal catalytic activity is not required under these conditions (Fig. 3). Future studies will be needed to resolve the stoichiometry and 3D structure of this complex within a membrane context to map the precise molecular interface.

Our proteasomal and lysosomal inhibitor experiments suggest that lysosome-associated pathways at least partially contribute to EXT1, EXT2, and EXTL3 degradation in chondrocytes rather than a proteasomal route (*SI Appendix*, Fig. S6), although the precise degradation route remains unresolved. Certain Golgi-resident glycosyltransferases have also been reported to escape the Golgi to the plasma membrane, where they are endocytosed and traffic sequentially through early and late endosomes to the lysosome (23). A recent proteomics-based study also reported that type-II transmembrane proteins, including EXTL3, can be released from their membrane anchors by the Golgi-resident intramembrane protease SPPL3 for secretion (24). However, whether EXT family proteins undergo similar processing or reach lysosomes through endocytic or intracellular trafficking pathways across diverse cell types remains unknown. EXTL3 may regulate EXT1/EXT2 turnover by promoting their trafficking to degradative compartments or could facilitate their recognition by degradation machinery (e.g., ubiquitination) (25, 26). Future work will determine the precise mechanisms for EXTL3-mediated co-polymerase degradation.

Previous studies have demonstrated that EXT1/EXT2 abundance and activity influence HS chain length (6, 27). In HEK293T cells, silencing *EXT1* or *EXT2* resulted in shorter HS chains whereas overexpression of functional EXT1 and EXT2 increased chain length (28). The same study reported longer HS chains following *EXTL3* silencing, although the underlying mechanism was unclear at the time. Our findings provide a potential explanation by linking EXTL3 deficiency to increased EXT1/EXT2 protein abundance and prolonged half-lives. Together with our size exclusion profiling of radiolabeled HS chains showing longer chains in *EXTL3*^-/-^ cells, these data suggest that EXTL3 regulates not only the initiation of HS chains but also the availability of the EXT1/EXT2 polymerase that elongates those chains. Notably, EXTL3 overexpression in HEK293T cells did not alter chain length (28). This suggests that the relationship is not linear and that above endogenous levels, chain length may instead be limited by GAGosome assembly or polymerase activity. A second non-exclusive possibility is that EXTL3 loss reduces the number of HS chains initiated on proteoglycan core proteins, thus increasing the accessibility to UDP-sugar donors to enable more polymerase activity per chain to favor elongation.

Interestingly, genetic ablation of *EXT1* or *EXT2* resulted in near-complete loss of cell surface HS, whereas approximately 10% of the chains remained in *EXTL3^-/-^* chondrocytes and were found to be longer than HS in wild-type cells (Fig. 5). Previous studies have reported a complete loss of detectable HS in EXTL3-deficient gastric cancer cells (29) and CHO-K1 cells (30), yet low but detectable HS levels were observed in *Extl3^-/-^* mouse embryos (31). These diverse findings may reflect cell-type-specific regulation of HS biosynthesis or differences in the sensitivity of the analytical approaches used across studies. Two other exostosin family members, EXTL1 and EXTL2, also harbor GlcNAc transferase activity, but neither is a plausible source for initiating HS assembly in *EXTL3^-/-^* cells since EXTL1 does not act on the tetrasaccharide linker (4), and EXTL2 has been reported to “cap” the phosphorylated linker by adding α-GlcNAc, terminating rather than initiating chain synthesis (32). In biochemical assays, EXT1/EXT2 efficiently elongated primed substrates but showed limited initiation activity on the unprimed linker under the in vitro conditions tested (18). Here we show that increased EXT1/EXT2 abundance due to loss of EXTL3 contributes to residual HS synthesis detected in *EXTL3^-/-^* cells. The GAG profile of low HS and high CS levels in *EXTL3^-/-^* cells is also likely driven by competition for the same tetrasaccharide linker by chondroitin sulfate biosynthetic machinery (CSGALNACT1/2) (*SI Appendix*, Fig. S7*B*). The mechanism driving residual HS production requires further investigation, including consideration of alternative initiation mechanisms.

Pathogenic variants in EXT1 and EXT2 cause MHE, and genetic studies in mice have demonstrated that reduced EXT function contributes to exostosis formation (27, 33, 34). Our identification of EXTL3-dependent regulation of EXT1/EXT2 stability raises the possibility that polymerase turnover influences residual HS biosynthetic capacity in disease-associated backgrounds. EXTL3 may also be a modifier locus impacting EXT1/EXT2 function in MHE. Furthermore, biallelic *EXTL3* mutations were reported to cause a distinct human syndrome of skeletal dysplasia, immunodeficiency, and neurodevelopmental defects (35, 36). Intriguingly, two separate studies describing this disorder showed reduced yet detectable HS levels in patient-derived fibroblast lines, with one group showing reduced yet longer HS chains in EXTL3-mutant fibroblasts harboring a hypomorphic variant. Although the functional consequences of EXT1/EXT2 and EXTL3 mutations have primarily been investigated in relation to HS biosynthesis, our findings suggest that altered polymerase interactions and/or stability may represent additional pathogenic mechanisms worth examining. Future studies using disease-associated EXT1, EXT2, and EXTL3 variants could determine whether these regulatory interactions influence complex formation, HS abundance and composition, and disease-related cellular phenotypes.

## Materials and Methods

### Cell culture

TC28a2 (Sigma-Aldrich #SCC042) and HEK293T cells (ATCC CRL-3216) were cultured in DMEM (Gibco) with 10% (v/v) FBS (Gibco) and 1% (v/v) penicillin/streptomycin at 37°C under an atmosphere of 5% CO2/95% air. HeLa cells (ATCC CCL-2) cells were grown MEM (Gibco) supplemented with 10% (v/v) FBS and 1% (v/v) penicillin/streptomycin at 37°C under an atmosphere of 5% CO2/95% air. For routine passaging, all cells listed above were detached using 0.05% trypsin-EDTA (Thermo Fisher Scientific), sub-cultured every 3 to 4 days, and revived from liquid nitrogen after ≤ 10 passages.

### Generation of HiBiT-tagged cell lines

Endogenous HiBiT tags were introduced at the *EXT1* or *EXT2* loci, respectively, in TC28a2 human chondrocytes and HeLa cells using the Alt-R CRISPR-Cas9 ribonucleoprotein (RNP) system (IDT) using single-stranded oligodeoxynucleotide (ssODN) HDR donors. Target-specific Alt-R crRNAs were designed against sequences spanning the native stop codon of each gene (*EXT1*: 5′-CUCAAAGUCGCUCAAUGUCU-3′; *EXT2*: 5′-GUUUCAUAAGCUGCCAAUGU-3′). Antisense-strand Alt-R HDR donor oligos (IDT) were designed to insert the 33-nt HiBiT sequence (5’-GTGAGCGGCTGGCGGCTGTTCAAGAAGATTAGC-3’) in frame immediately 5′ of the endogenous stop codon, flanked by 80 bp homology arms, thus yielding EXT1-HiBiT and EXT2-HiBiT endogenous fusions.

Each crRNA was annealed to unlabeled Alt-R tracrRNA (IDT) in Nuclease-Free Duplex Buffer (IDT) by heating at 95°C for 5 min and cooling to room temperature on the bench. RNP complexes were assembled per 96-well reaction by combining crRNA:tracrRNA duplex, Alt-R S.p. Cas9 (IDT) freshly diluted in Opti-MEM (Thermo), and Cas9 Plus Reagent (Thermo) followed by a 5 min incubation at room temperature. Transfection complexes were then formed by adding Lipofectamine CRISPRMAX Cas9 Transfection Reagent (Thermo Fisher) and the corresponding HDR donor oligo (3 nM final concentration) to the RNP mix, followed by a 20 min incubation at room temperature. During the incubation, cells were washed with PBS, lifted with 0.05% trypsin/EDTA (Corning), pelleted by centrifugation (400x*g*, 5 min), resuspended in complete medium without antibiotics, counted, and diluted to 4 x 10^5^ cells/mL. Reverse transfection was performed by adding 50 µL of transfection complex to each well of a 96-well plate followed by 100 µL of the cell suspension (4 x 10 cells/well) including Alt-R HDR Enhancer (IDT, 30 µM final concentration). The media was replaced after 24 h with 150 µL fresh antibiotic-free complete media. Cells were cultured at 37°C for 72 h before passaging and expansion. Knock-in efficiency was assessed by isolating genomic DNA (Qiagen DNeasy Kit), amplifying the targeted locus by PCR with primers outside each homology arm, and analysis via Sanger sequencing using the Synthego ICE analysis tool (https://ice.editco.bio/). Clonal lines were derived by limiting dilution and validated by junction PCR, Sanger sequencing, and HiBiT luminescence.

### Immunoblotting and luminescence HiBiT blotting

Cells were lysed in RIPA lysis buffer (EMD Millipore) supplemented with protease inhibitors (Roche). Protein concentrations were determined by Bicinchoninic Acid (BCA) assay (Thermo Scientific). Lysates were diluted to equal protein concentration in 1X NuPAGE® LDS Sample Buffer (Thermo Fisher Scientific, #B0007), separated on SDS-PAGE gels (4-12% Bis-Tris, NuPAGE, Invitrogen), and transferred onto nitrocellulose membranes (Thermo Scientific).

For immunoblotting, membranes were blocked with Intercept Blocking Buffer (LI-COR Biosciences) for 1 hour at room temperature. Membranes were then incubated with primary antibodies in 5% BSA in TBST against EXT2 (1:1000; Santa Cruz Biotechnology, sc-514092), EXTL3 (1:300; R&D Systems AF2635), FLAG (1:5000; Sigma-Aldrich F3165), GAPDH (1:2500; Cell Signaling Technology, #5174), and β-actin (1:5000; Cell Signaling Technology, #3700) overnight at 4°C. Following washes in TBST, membranes were incubated for 1 hour at room temperature with IR dye-conjugated secondary antibodies in 5% BSA in TBST: donkey anti-mouse IRDye 800CW (1:14000; LI-COR Biosciences, cat# 926-32212), donkey anti-rabbit IRDye 680RD (1:14000; LI-COR Biosciences, cat# 926-68073), or donkey anti-goat IRDye 680RD (1:2500; LI-COR Biosciences, cat# 926-68074). Blots were visualized on an Odyssey infrared imaging system (LI-COR Biosciences). Band intensities were quantified using ImageJ and normalized to housekeeping proteins. Uncropped western blot images are included in Supplementary Figures S8-S10 in the *SI Appendix*.

HiBiT-tagged proteins were detected using the Nano-Glo HiBiT Blotting system (Promega, #N2410). Briefly, following transfer, the nitrocellulose membrane was rinsed in TBST for 30 mins to remove residual buffer and solubilize the HiBiT tag. The membrane was then incubated with a 200-fold dilution of LgBiT protein in 1X Nano-Glo Blotting Buffer for 1 hour at room temperature or overnight at 4°C with gentle rocking. The Nano-Glo Luciferase Assay Substrate was subsequently diluted 500-fold into the solution, gently mixed, and incubated for 5 minutes at room temperature. Blots were imaged on a chemiluminescence imager with optimized exposure times to capture both weak and strong luminescence signals.

### Co-immunopurification experiments

Cells were lysed in Pierce IP Lysis Buffer (Thermo Scientific, #87787) supplemented with protease inhibitors (Roche). Protein concentrations were determined by Bicinchoninic Acid (BCA) assay (Thermo Scientific Pierce). All IP pulldown experiments were performed using the Dynabeads Protein G Immunoprecipitation Kit (Invitrogen, #10007D).

For IPs of endogenously expressed proteins, Protein G Dynabeads (100 µL) were incubated with 4 µg of anti-HiBiT antibody (Promega, #N7200), mouse monoclonal anti-EXTL3 (R&D Systems, MAB2635-SP), or goat polyclonal anti-EXTL3 (R&D Systems, #AF2635) in 1X Antibody Binding and Washing buffer for 10 min at room temperature. Normal 4 µg mouse IgG (Cell Signaling Technology, #5873S) or untagged wild-type lysate was used as a control. Equal amounts of total lysate (3 mg, diluted to a final volume of 1 mL) were added to the antibody-conjugated beads and incubated overnight at 4°C with rotation.

For IP of overexpressed proteins, Protein G Dynabeads (50 µL) were incubated with 1 µg of anti-FLAG antibody (Sigma-Aldrich, #F3165) or goat polyclonal anti-EXTL3 (R&D Systems #AF2635) in 1X Antibody Binding and Washing buffer. Equal amounts of total lysate (1 mg; diluted to a final volume of 500 µl) were added to the antibody-conjugated beads and incubated overnight at 4°C with rotation. Following incubation, beads were washed three times with IP lysis buffer and three times with kit-supplied washing buffer containing 0.1% Tween-20. To minimize non-specific protein retention, beads were resuspended in washing buffer and transferred to a clean microcentrifuge tube prior to elution. For LC-MS/MS, bound proteins were eluted in 50 mM triethylammonium bicarbonate (Sigma-Aldrich) containing 5% sodium dodecyl sulfate (Sigma-Aldrich) at 95°C for 10min and subjected to protein digestion and processing for LC-MS/MS analysis or stored at -80°C. For immunoblotting, bound proteins were eluted in the same elution buffer and diluted to 1X in NuPAGE LDS Sample Buffer prior to SDS-PAGE.

### Liquid chromatography tandem mass spectrometry (LC-MS/MS) proteomics

Eluted proteins were reduced by incubation with 10 mM of dithiothreitol (Sigma-Aldrich) at 56°C and alkylated with 27.5 mM of iodoacetamide (Sigma-Aldrich) at room temperature in dark. After alkylation, the proteins were trapped and washed over suspension trapping columns (S-Trap micro, ProtiFi) and then digested on-column using trypsin/LysC (Promega) at 37°C overnight. Digested peptides were separated on an Acclaim PepMap RSLC C18 column (75 µm x 15 cm) and eluted into the nano-electrospray ion source of an Orbitrap Eclipse™ Tribrid™ mass spectrometer (Thermo Fisher Scientific) at a flow rate of 200 nL/min. The elution gradient consisted of 1-40% acetonitrile in 0.1% formic acid over 320 minutes followed by 10 minutes of 80% acetonitrile in 0.1% formic acid. The spray voltage was set to 2.2 kV and the temperature of the heated capillary was set to 275 °C. Full MS scans were acquired from m/z 300 to 2000 at 60k resolution, and MS/MS scans following collision-induced dissociation (CID) with the collision energy at 38% were collected in the ion trap. The spectra were analyzed using SEQUEST (Proteome Discoverer 2.5, Thermo Fisher Scientific) with mass tolerance set as 20 ppm for precursors and 0.5 Da for fragments. The search output was filtered within the program to reach a 1% false discovery rate at protein level and 10% at peptide level. The quantitation was performed based on spectral counts. The peptide spectral counts (PSM) were normalized to Normalized Spectral Abundance Factor (NSAF) and proteins not found in an individual replicate were assigned a value of 0. GraphPad Prism (v10.8) was then used for data visualization of differential protein abundance analysis. Functional annotation and ontology analysis of the enriched proteins were performed using Metascape (http://metascape.org/) (37).

### Proximity Ligation Assays (PLA)

Cells were seeded at a density of 7,000 cells per well on coverslips in a 96-well plate and allowed to adhere overnight. Cells were fixed with 4% paraformaldehyde (PFA) at room temperature for 20 minutes, followed by antigen retrieval using 10 mM sodium citrate buffer containing 0.05% Tween-20 (pH 6.0) at 60°C for 30 minutes. Cells were then permeabilized with 1% Triton X-100 in PBS for 5 minutes at room temperature. Proximity ligation assay (PLA) was performed using Duolink In Situ PLA Detection Reagents FarRed (Sigma-Aldrich) according to the manufacturer’s instructions. Cells were blocked with Duolink blocking solution supplemented with 2% human serum for 60 minutes at 37°C. Primary antibody incubation was carried out overnight at 4°C in 2% BSA in PBS using goat anti-EXTL3 (R&D Systems, AF2635; 1:100), rabbit anti-GM130 (Cell Signaling Technology, 12480T; 1:1,000), and mouse anti-HiBiT (Promega, N7200; 1:500) antibodies. Following two washes with PBS for 5 minutes each with gentle agitation, cells were incubated with Duolink In Situ PLA anti-mouse PLUS and anti-goat MINUS probes (Sigma-Aldrich) diluted 1:5 in Duolink Antibody Diluent for 1 hour at 37°C. Cells were washed twice with PBS for 5 minutes each before and after ligation, which was performed in 1x Duolink Ligation buffer for 30 minutes at 37°C. Rolling circle amplification was subsequently carried out using 1x FarRed amplification buffer for 100 minutes at 37°C. After washing twice with PBS for 10 minutes each, samples were stained with an anti-rabbit Alexa Fluor 488-conjugated secondary antibody (Thermo Scientific, A-21206; 1:500) in 2% BSA in PBS for 30 minutes, followed by two 5-minute washes with PBS. Coverslips were mounted using ProLong Gold Antifade Mountant with DAPI (Thermo Fisher), allowed to cure for 15 minutes, and sealed with clear nail polish. The corresponding *EXTL3^-/-^* lines were processed in parallel as negative controls. Images were acquired on a Keyence BZ-X1000 microscope. PLA puncta were quantified in Fiji/ImageJ.

### Generation of CRISPR/Cas9-mediated knockout cell lines

To generate *EXT1^-/-^*, *EXT2^-/-^*, and *EXTL3^-/-^* knockout cell lines in TC28a2 cells, we utilized CRISPR/Cas9 gene editing using the following sgRNA sequences: non-targeting control: (5’-ACGTTCGAGTACGACCAGCT-3’), *EXT1* (5’-CTCTTTTCTAAGGATCATCC-3’), *EXT2* (5’-TCCATCGATGTGCTTAACCA-3’), and *EXTL3* (5’-CGTGTTACCGAGGTTCATTT-3’). Cas9-expressing cells were first generated by transducing TC28a2 cells with lentiviral particles produced in HEK293T cells. Briefly, HEK293T cells were co-transfected using FuGENE 6 (Promega) with the Cas9 expression plasmid lentiCas9-Blast (Addgene #52962, a gift from Feng Zhang), packaging plasmid psPAX2 (Addgene #12260, a gift from Didier Trono), and envelope plasmid pMD2.g (Addgene #12259, a gift from Didier Trono). Lentiviral supernatants were collected after 48 hours, filtered through a 0.45 μm syringe filter, and applied to TC28a2 cells, followed by selection with blasticidin (2 μg/mL).

To achieve gene knockout lines, sgRNA sequences were cloned into the lentiGuide-puro vector (Addgene #52963, a gift from Feng Zhang). Lentiviral particles were produced in HEK293T cells via co-transfection with pMD2.g and psPAX2 using FuGENE 6 and the lentiviral particles produced were used to transduce Cas9-expressing TC28a2 cells. Transduced cells were selected with puromycin (0.2 μg/mL) for at least 4 days, and surviving cells were seeded onto 96-well plates via limiting dilution to establish clonal populations. Loss-of-function editing was confirmed by Sanger sequencing of the target locus, and complete loss of protein expression for EXT2 and EXTL3 were verified by immunoblot.

### Rescue experiments

Codon-optimized EXTL3 cDNA vectors were synthesized by Twist Bioscience and used for transfections and rescue experiments. TC28a2 *EXTL3^-/-^* cells (or *EXTL3^-/-^* in EXT1-HiBiT background) were seeded in 6-well plates at a density of 200,000 cells/well and allowed to adhere overnight. Next, the cells were transfected with EXTL3 expression plasmids (500 ng) using 6 µl of Lipofectamine LTX and 2.5 µl of PLUS reagent per well, following the manufacturer’s protocol. After a 48-hour incubation, cells were washed with ice-cold PBS and harvested in lysis buffer for immunoblotting to evaluate protein expression.

### Plasmid construction and domain-swap design

Expression constructs for human EXTL3 were generated in the pGEn17 expression vector and were purchased from Twist Bioscience. To investigate the molecular determinants governing the interaction between EXTL3 and the EXT1/EXT2 complex, human EXTL3 was divided into three distinct structural segments: the N-terminal cytoplasmic and transmembrane (TM) domain (residues 1-61 aa), the coiled-coil stem domain (residues 62-150 aa), and the luminal globular domain (residues 151-919 aa). To evaluate the functional properties of the individual domains, domain-swapped constructs were generated by replacing the EXTL3 luminal globular domain with a GFP-FLAG tag linked by a GGSSGS linker, or by substituting the EXTL3 TM domain with the TM domain of human MAN2A1 (residues 1-39 aa, a resident Golgi mannosidase). Chimeric constructs containing the EXTL3 stem region (residues 62-150 aa) were engineered by anchoring the stem sequence with the MAN2A1 TM domain (residues 1-39 aa) and pairing it with MAN2A1-FLAG or GFP-FLAG globular domains.

To map the specific regions within the EXTL3 stem domain responsible for binding, the stem was dissected into three sequential sub-segments: Stem1 (residues 62-97, 36 aa), Stem2 (residues 98-126, 29 aa), and Stem3 (residues 127-150, 24 aa). These stem segments were cloned individually or in pairwise combinations, fused downstream of the MAN2A1-TM anchor (residues 1-39 aa), and coupled with a GFP-FLAG tag via a GGSSGS linker. A construct expressing the MAN2A1 TM-stem region (residues 1-80 aa, s-MAN2A1) served as a negative control, whereas a full-length EXTL3 stem chimera (s-EXTL3) served as a positive control. All constructs listed above were generated by and obtained from Twist Bioscience.

Constructs were transfected into *EXTL3^-/-^* Tc28a2 cells in both EXT1-HiBiT and EXT2-HiBiT backgrounds, with EXTL3 knockout lines verified by Western blot. Following transfection using Lipofectamine LTX (Thermo) following the manufacturer’s protocol, co-immunopurification pulldowns were performed using anti-EXTL3 or anti-FLAG antibodies to evaluate interactions with EXT1 and EXT2.

### Transfection and co-immunopurification experiments with chimeric EXTL3 constructs

TC28a2 EXT1-HiBiT *EXTL3^-/-^* cells were seeded in 10 cm tissue culture dishes at a density of 2.0 x 10^6^ cells/plate to achieve 70-80% confluency at the time of transfection. Twenty-four hours post-seeding, cells were washed with PBS and transfected using 20 µl of Lipofectamine LTX, 12 µl of PLUS reagent, and 3 µg of human EXTL3 or chimeric expression plasmids. DNA-lipid complexes were prepared in 1 ml Opti-MEM, added dropwise to the dishes containing 4 ml of fresh Serum-free DMEM medium then replaced with complete medium after a 4-hour incubation with serum-free media. Cells were harvested 48 hours post-transfection and processed for immunopurification and immunoblotting as described above.

HEK293-F cells (FreeStyle^TM^ 293-Fcells, Thermo Fisher Scientific) were maintained at 0.5-3.0×10^6^ cells/mL in a humidified CO_2_ platform shaker incubator at 37°C with 50% relative humidity and 125 RPM. Transient transfection was performed using HEK293-F cells in the expression medium comprised of a 9:1 ratio of Freestyle^TM^293 expression medium (Thermo Fisher Scientific) and EX-Cell expression medium including Glutmax (Sigma-Aldrich). Transfection was initiated by the addition of plasmid DNA and polyethyleneimine as transfection reagent (linear 25-kDa polyethyleneimine, Polysciences, Inc.). Twenty-four hours post-transfection the cell cultures were diluted with an equal volume of fresh media supplemented with valproic acid (2.2 mM final concentration) and protein production was continued for an additional 5 days at 37°C, 125 RPM and 5% CO_2_. Cells were harvested and processed for immunopurification and immunoblotting as described above.

### Immunofluorescence staining and confocal microscopy

To assess EXT1-HiBiT and EXT2-HiBiT subcellular localization, 100,000 cells/well were seeded on glass coverslips in 12-well plates and allowed to adhere overnight. To confirm localization of the EXTL3 chimeric constructs, 100,000 cells/well were seeded on glass coverslips in 12-well plates, transfected with respective plasmids using methods described above, and incubated for 24 hours at 37°C. Subsequently, cells were washed with PBS and fixed with 4% paraformaldehyde, as described above. For EXTL3 detection, an additional antigen retrieval step was performed using 10 mM sodium citrate buffer containing 0.05% Tween-20 (pH 6.0) at 60°C for 30 minutes. Cells were then permeabilized with 1% Triton X-100 and blocked with 2% BSA in PBST for 1 hour at room temperature. Primary antibodies against HiBiT (Promega, N7200; 1:500), EXTL3 (R&D Systems, AF2635; 1:100), and GM130 (Cell Signaling Technology, 12480T; 1:1000) were applied in 2% BSA/PBST overnight at 4°C, followed by three PBS washes (10 min each). Cells were then incubated with the following secondary antibodies: anti-mouse IgG AlexaFluor 647 (Invitrogen, #A21235, 1:500), anti-rabbit IgG Alexa Fluor 568 (Thermo Scientific, A10042; 1:500), or anti-goat-IgG Alexa Fluor 647 (Thermo Scientific, A-21447; 1:500) for 1 hour at room temperature. Coverslips were washed three times with PBS, mounted using ProLong Gold antifade reagent containing DAPI (Thermo Scientific, #P36941), and sealed with clear nail polish. Imaging was performed on an Olympus IX83 Confocal Microscope.

### Cycloheximide (CHX) chase assays

Protein half-lives were determined using a cycloheximide chase assay. TC28a2 EXT1-HiBiT wild-type and *EXTL3^-/-^* cells, alongside parental wild-type and *EXT1^-/-^* cells, were treated with cycloheximide at a final concentration of 10 µg/mL to inhibit de novo protein synthesis and were harvested at 0, 4, 8, 24, and 48 hours post-treatment. Following cell lysis in RIPA buffer, protein extracts were resolved and analyzed by Western blotting as described above. All experiments were performed with at least four independent biological replicates. Western blot band intensities were quantified using ImageJ software. Protein signal intensities were first normalized to the GAPDH loading control and subsequently normalized relative to the 0-hour time point for each experiment. Protein turnover kinetics and half-lives were quantified in GraphPad Prism by fitting the data to a one-phase exponential decay model constrained with Y0 = 1 and a non-zero plateau. For proteins that did not reach 50% degradation (Y = 0.5) within the 48-hour experimental window, the half-life was indicated as greater than 48 hours.

### Proteasome and lysosome inhibitor treatments

TC28a2 EXT1-HiBiT cells (5 x 10^5^ cells/well) were seeded in 6-well plates and allowed to adhere overnight. Cells were then treated for 24 h with DMSO (vehicle), cycloheximide (CHX, 10 µg/mL) alone, CHX in combination with proteasome inhibitor MG132 (2.5 µM; Fisher Scientific, #NC3786512), or CHX along with the lysosomal inhibitor bafilomycin A1 (0.25 µM; Cayman Chemical Company, #11038). After incubation, cell lysates were harvested and analyzed via immunoblotting and luminescent blotting as described above.

### Flow cytometry

Generally, cells were grown to ∼80% confluent in monolayer culture, washed twice with PBS, and detached using Accutase (Sigma-Aldrich, #A6964) via incubation for 5 min at room temperature. Cells were then resuspended in PBS with 0.1% BSA (FACS buffer). Where applicable, lifted cells were pre-treated with 5 mU/mL each of heparin lyase I, II, and III (BBI Solutions) for 30 min at 37 °C to generate HS neoepitopes for 3G10 binding, or with 2 mU/mL chondroitinase ABC (Sigma-Aldrich, #C3667-5UN) to generate the CS neoepitope for 2B6 binding. Next, cells were incubated in suspension for 30 min at 4°C with 0.5 μg/mL mAb 10E4 (AMSBio #370255-1, Clone F58-10E4, 1:5000), 1 μg/mL mAb 3G10 (AMSBio, #370260-S, clone F69-3G10, 1:1000), 1 μg/mL mAb 2B6 (AMSBio # 270432-CS, Clone 2B6, 1:200), 1 μg/mL mAb CS-56 (Sigma-Aldrich #C8035, 1:1000), respectively. Bound 10E4 and CS-56 IgM antibodies were detected with 2 μg/mL anti-mouse IgM AlexaFluor 647 (Invitrogen, #A-21238, 1:1000). Primary IgG antibodies 3G10 and 2B6 were detected with 2 μg/mL anti-mouse IgG AlexaFluor 647 (Invitrogen, #A21235, 1:1000). Flow cytometry was performed using a CytoFLEX S instrument (Beckman Coulter; ≥10,000 events/sample). Live cells were gated based on forward and side scattering. The extent of protein binding was quantified using the geometric mean of the fluorescence intensity. Unstained negative controls were included in each experiment. Data were plotted and analyzed in GraphPad Prism v10.8.

### Radiolabeling, GAG isolation, and size exclusion chromatography

TC28a2 wild-type or *EXTL3^-/-^* cells (5 x 10^5^ cells/well) were seeded in 6-well plates and let adhere overnight, then incubated in F12 medium (Thermo Scientific) supplemented with 10% dialyzed FBS for 30 min. Cells were then radiolabeled with 20 μCi/mL [^35^S]sulfate in F12 media (+ 10% dialyzed FBS) for 24 hrs at 37°C. Cells were then washed with PBS, lifted with trypsin, and pelleted. The trypsin fraction containing released glycosaminoglycans was collected and treated with Pronase (0.5 mg/mL, Sigma-Aldrich) overnight at 37°C with gentle agitation. GAGs were isolated as previously described (38). Briefly, each sample was filtered and loaded onto a DEAE-Sephacel column equilibrated with wash buffer (50 mM sodium acetate, 200 mM NaCl, 0.1% Triton X-100 (v/v), pH 6.0). GAGs were eluted with buffer containing 50 mM sodium acetate and 2M NaCl (pH 6.0) then subsequently passed through a PD-10 desalting column (Cytiva) and lyophilized overnight. To remove chondroitin sulfate prior to HS analysis, purified GAGs were digested with 5 mU chondroitinase ABC for 18 hrs at 37°C in chondroitinase buffer (50 mM Tris, 50 mM NaCl, pH 7.9). HS polysaccharides were purified from this solution via DEAE-Sephacel and desalted on a PD-10 column as described above. HS chains were analyzed by size exclusion chromatography (Sepharose CL-6B column 1.7 cm x 80 cm; 50 mM sodium acetate, 0.2M NaCl, pH 6.0), as described previously (39). Weighted K_av_ was calculated for each sample as the sum of the K_av_ values of each fraction multiplied by the proportion of total [^35^S] counts per fraction, Σ(K_av_*i* x *f*□), where *f*□ is the fraction of total counts eluting in fraction *i*.

### Statistics and Reproducibility

Statistical tests, sample sizes, and numbers of biological replicates are indicated in the figure legends. Statistical significance was indicated by the following: ****p < 0.0001; ***p < 0.001; **p < 0.01; *p < 0.05. All tests were two-sided and were performed using Prism v10 (GraphPad). Measurements were taken from distinct biological samples, and the number of biological replicates is indicated in the figure legends. Error bars represent mean ± standard deviation. Western blots were performed at least three times independently and representative images are shown in the figures.

## Acknowledgements

We thank IBEX Technologies for their in-kind donation of heparin lyase enzymes. We thank Drake Miller (UGA) for guidance on the proximity ligation assays. We also thank Drs. Ana Ramirez and Camilo Perez, Eric Cester, and Mahboobeh Faraminlashkarian (UGA) for helpful discussions and experimental contributions in support of this project. This work was supported by NIH grants to R.J.W. (R21AR080957, R35GM150736), NIH grant to K.M. (R01GM154846), and the NSF BioFoundry: Glycoscience Research, Education, and Training (BioF:GREAT, 2400220, to L.W. and K.W.M.). During the preparation of this work, the authors used Claude Opus 5 (Anthropic) for assistance with language editing and stylistic refinement. After using this tool, the authors reviewed and edited the content as needed and take full responsibility for the content of the manuscript.

## Data Availability

All mass spectrometry data have been deposited to ProteomeXchange Consortium via the MassIVE partner repository (https://massive.ucsd.edu/ProteoSAFe/static/massive.jsp) with the dataset identifier MSV000104160. Any other data supporting the analyses in the manuscript are available from the corresponding author upon reasonable request.

## Author Contributions

Unless otherwise noted, X.D. performed the experimental work and analyzed the data. P.Z. generated, processed, and analyzed the proteomics data. K.G. and B.K. performed flow cytometry and immunoblotting experiments. J.C.M. performed size exclusion analyses of radiolabeled glycosaminoglycans. D.C. and K.W.M. generated the chimeric plasmid constructs for co-IP and rescue experiments and performed transfections in HEK293F cells. X.D., L.W., and R.J.W. conceived the project and wrote the manuscript, with input from all listed co-authors.

