## Supplementary Information for "A non-catalytic function of EXTL3 controls EXT1/EXT2 co-polymerase turnover and heparan sulfate chain length"

*Correspondence should be addressed to R.J.W. and L.W. (co-corresponding):
Email: ryan.weiss@uga.edu; lwells@ccrc.uga.edu


**This PDF file includes:**

Supplementary Figures S1-10

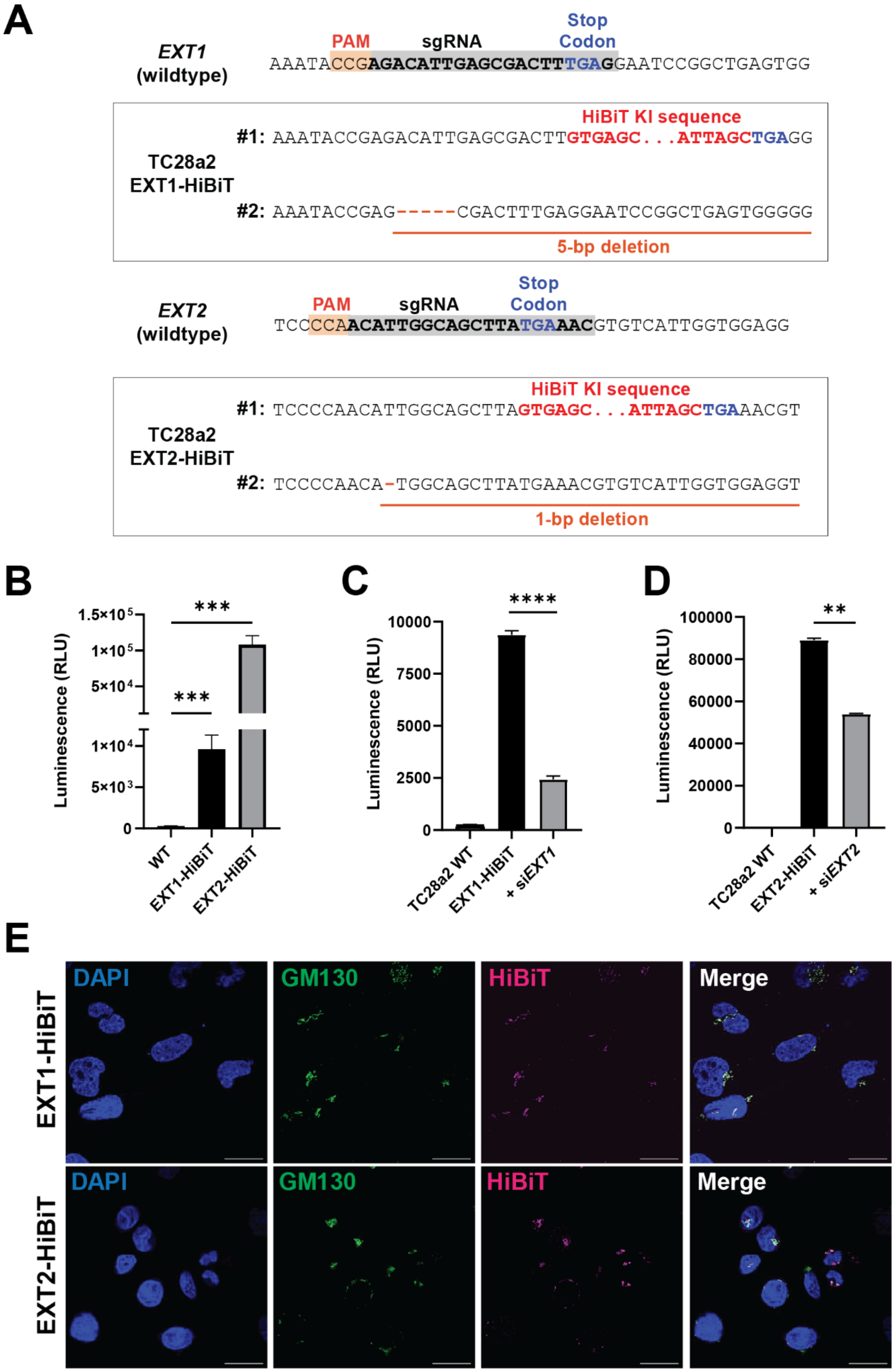


**Supplementary Figure S1. Validation of TC28a2 EXT1-HiBiT and EXT2-HiBiT clonal cell lines.** (**A**) Sanger sequencing of the targeted loci in EXT1-HiBiT and EXT2-HiBiT clonal cell lines.

The sgRNA target sequence, PAM, and native stop codon are indicated in the parental TC28a2 wild-type sequences. (**B**) Luminescence quantification in wild-type, EXT1-HiBiT, and EXT2-HiBiT cell lysates measured as relative light units (RLU) using the Nano-Glo Lytic Detection kit. (**C**) Luminescence quantification for EXT1-HiBiT cells transfected with an siRNA targeting *EXT1*. Wild-type and EXT1-HiBiT transfected with a scrambled siRNA were included as controls. (**D**) Luminescence quantification for EXT2-HiBiT cells transfected with an siRNA targeting *EXT2*. Wild-type and EXT1-HiBiT transfected with a scrambled siRNA were included as controls. (**E**) Confocal microscopy images of *EXT1*-HiBiT and EXT2-HiBiT cells probed for HiBiT (magenta), the cis-Golgi marker GM130 (green), and DAPI nuclei marker (blue). The scale bar represents 20 µm. Data are shown as mean ± SD from $n \geq 3$ independent experiments. Statistical tests are shown as $***p < 0.001$.

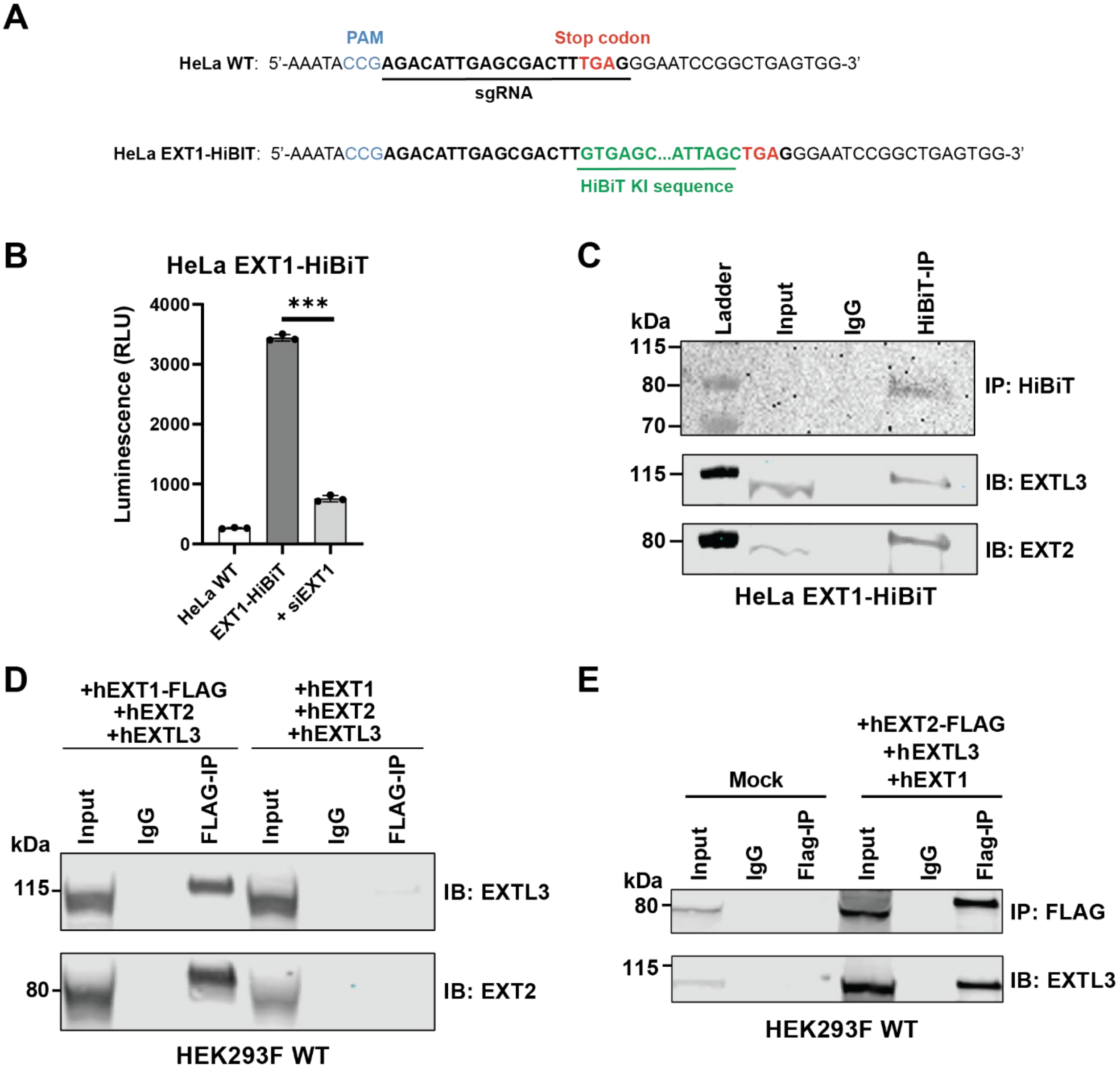


**Supplementary Figure S2. Validation of the EXTL3 and EXT1/EXT2 interaction in additional human cell lines**. (**A**) Validation of the targeted knock-in of HiBiT tag at the C-terminus of *EXT1* in HeLa cells by Sanger sequencing. (**B**) Luminescence quantification for HeLa EXT1-HiBiT cells transfected with an siRNA targeting *EXT1*. Wild-type and EXT1-HiBiT cells transfected with a scrambled siRNA were included as controls. (**C**) Western blot analysis for endogenous EXTL3 and EXT2 upon anti-HiBiT pulldown in HeLa EXT1-HiBiT cells. IgG served as a negative control. (**D**) Western blot analysis for EXTL3 and EXT2 upon anti-FLAG pulldown in HEK293F cells transiently co-transfected with hEXT1-FLAG, hEXT1, and hEXTL3. Co-transfection of HEK293F cells with hEXT1, hEXT2, and hEXTL3 constructs lacking a FLAG tag was used as a negative control. (**E**) Western blot analysis for EXTL3 upon anti-FLAG pulldown in HEK293F cells following transient co-overexpression of EXT1-FLAG, EXT1, and EXTL3. IgG pulldowns and mock transfected cells were used as negative controls. Data are shown as mean ± SD from $n \geq 3$ independent experiments. Statistical tests are shown as $***p < 0.001$. Uncropped western blot images are shown in the *SI Appendix*.

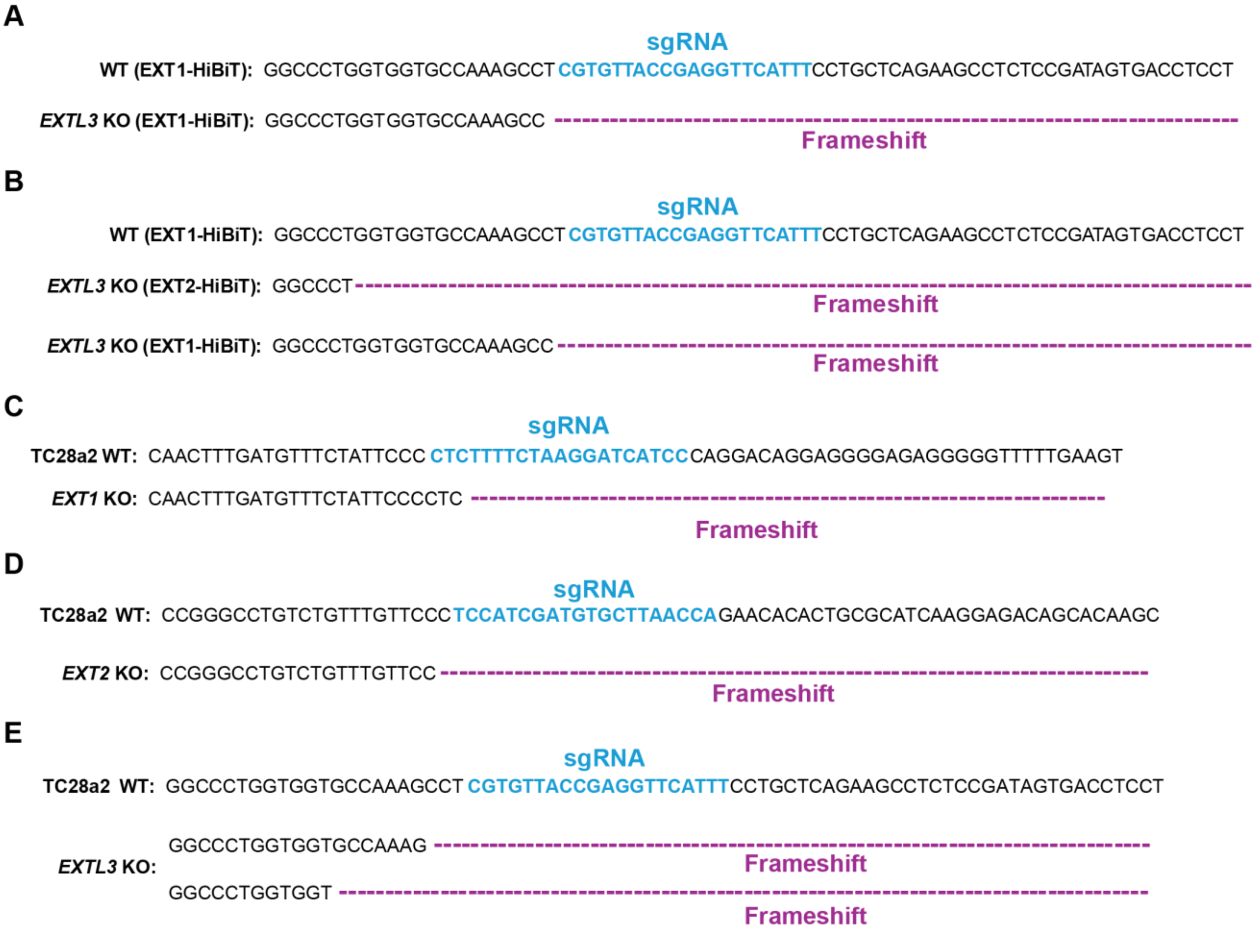


**Supplementary Figure S3. Knockout cell line validation and Sanger sequencing analysis.** (**A**) Sanger sequencing analysis confirmed frameshift *EXTL3* mutations in TC28a2 EXT1-HiBiT $EXTL3^{-/-}$ cells. (**B**) Sanger sequencing analysis confirmed *EXTL3* frameshift mutations in TC28a2 EXT2-HiBiT $EXTL3^{-/-}$ cells. (**C**) Sanger sequencing analysis confirmed frameshift mutations for TC28a2 $EXT1^{-/-}$ (C), $EXT2^{-/-}$ (D), and $EXTL3^{-/-}$ (E) knockout lines.

**A**

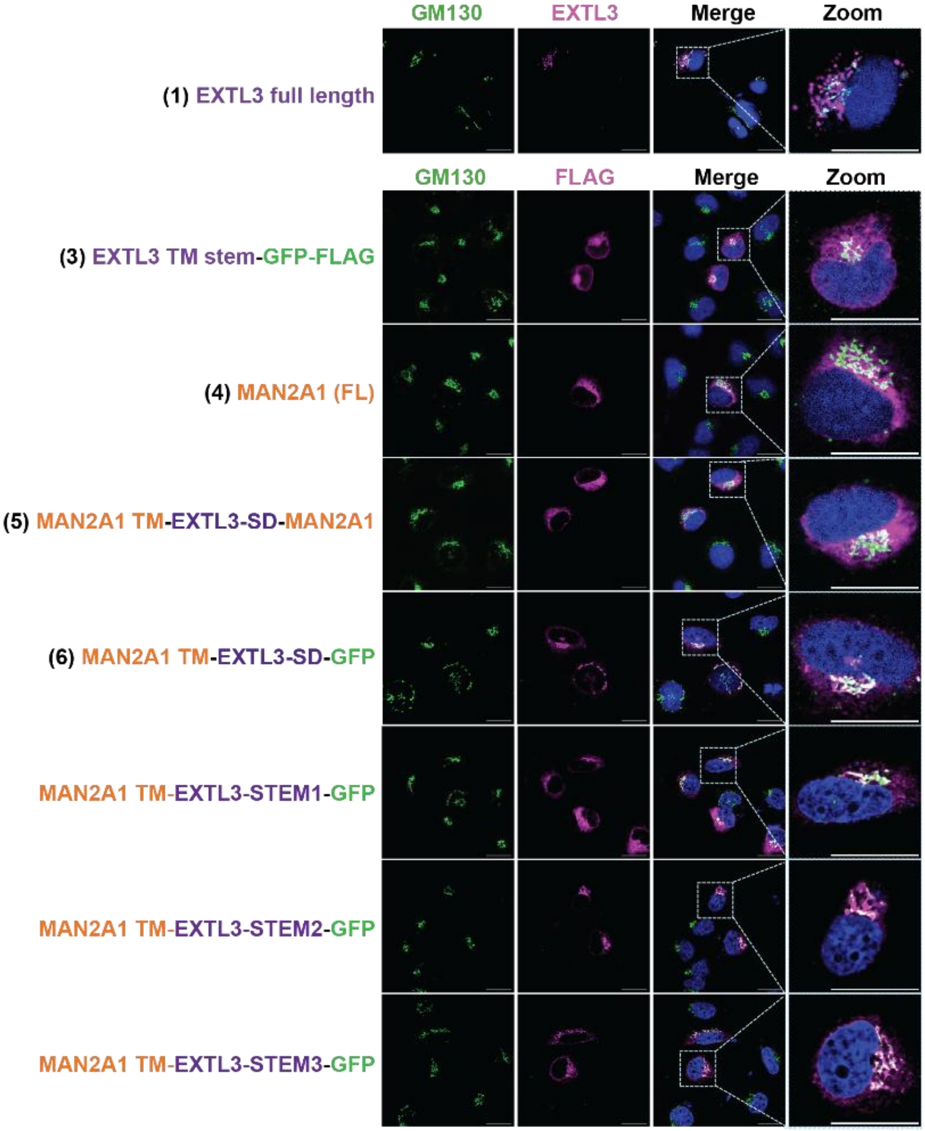


GM130
EXTL3
Merge
Zoom
(1) EXTL3 full length
GM130
FLAG
Merge
Zoom
(3) EXTL3 TM stem-GFP-FLAG
(4) MAN2A1 (FL)
(5) MAN2A1 TM-EXTL3-SD-MAN2A1
(6) MAN2A1 TM-EXTL3-SD-GFP
MAN2A1 TM-EXTL3-STEM1-GFP
MAN2A1 TM-EXTL3-STEM2-GFP
MAN2A1 TM-EXTL3-STEM3-GFP


**B**

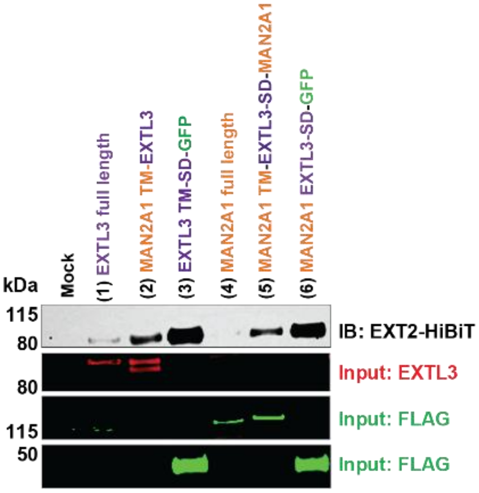


kDa
Mock
(1) EXTL3 full length
(2) MAN2A1 TM-EXTL3
(3) EXTL3 TM-SD-GFP
(4) MAN2A1 full length
(5) MAN2A1 TM-EXTL3-SD-MAN2A1
(6) MAN2A1 EXTL3-SD-GFP
115
80
IB: EXT2-HiBiT
80
Input: EXTL3
115
Input: FLAG
50
Input: FLAG


**C**

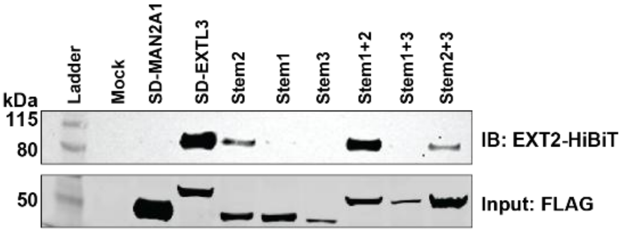


kDa
Ladder
Mock
SD-MAN2A1
SD-EXTL3
Stem2
Stem1
Stem3
Stem1+2
Stem1+3
Stem2+3
115
80
IB: EXT2-HiBiT
50
Input: FLAG

**Supplementary Figure S4. Subcellular localization and interaction analysis for domain-swapped EXTL3 chimeras.** (**A**) Confocal microscopy images assessing Golgi localization of domain-swapped plasmids using the cis-Golgi marker GM130. The scale bar represents 20 μm. (**B**) Immunoblot analysis for co-IP pulldowns from transfected TC28a2 EXT2-HiBiT cell lysates. (**C**) Immunoblot analysis for anti-FLAG co-IP pulldowns from transfected TC28a2 EXT2-HiBiT cell lysates. Uncropped western blot images are shown in the *SI Appendix*.

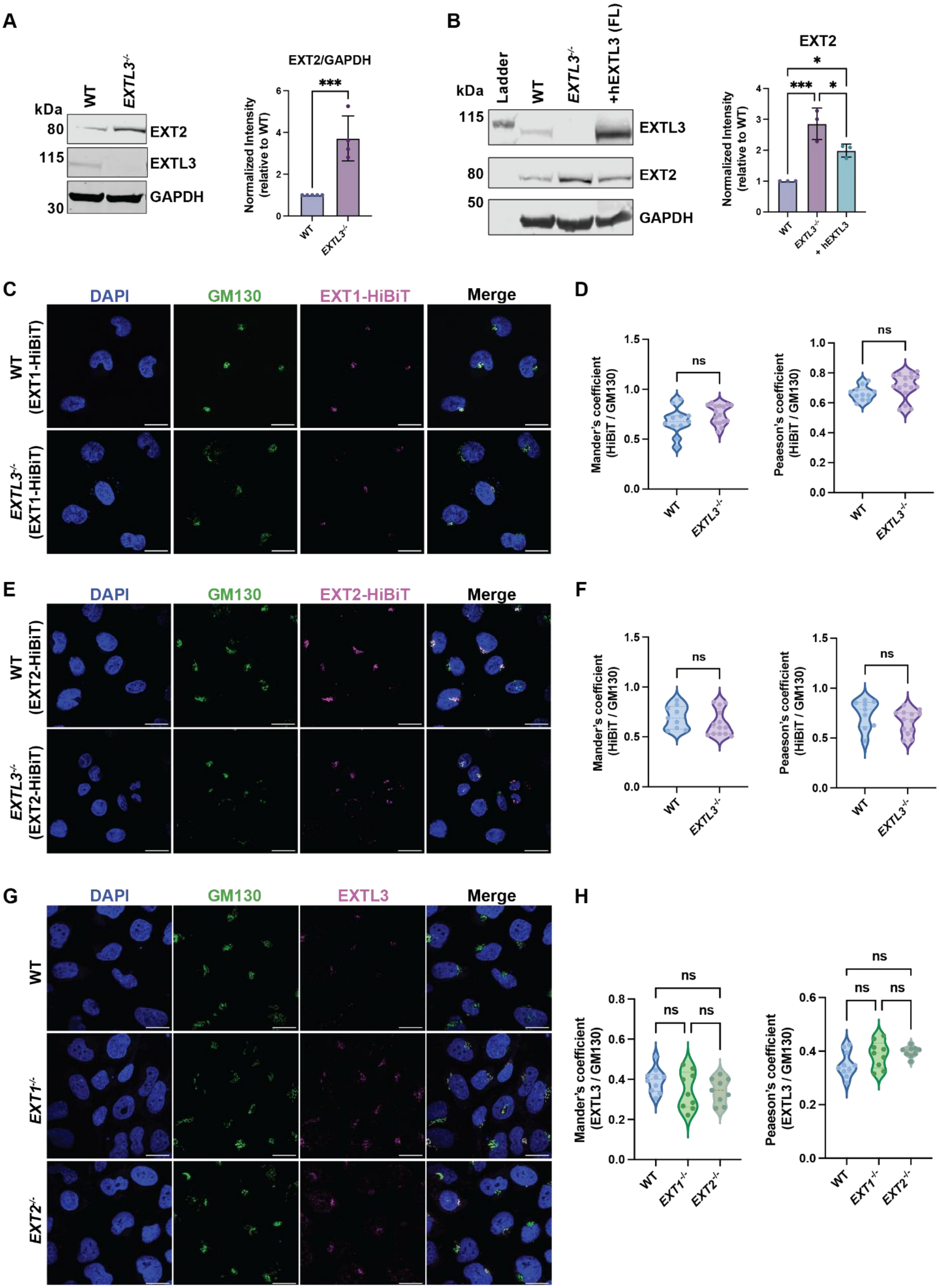


A
kDa
WT
EXTL3-/-
80
115
30
EXT2
EXTL3
GAPDH
EXT2/GAPDH
***
Normalized Intensity (relative to WT)
0 2 4 6
WT
EXTL3-/-
B
kDa
Ladder
WT
EXTL3-/-
+hEXTL3 (FL)
115
80
50
EXTL3
EXT2
GAPDH
EXT2
*
***
*
Normalized Intensity (relative to WT)
0 1 2 3 4
WT
EXTL3-/-
+ hEXTL3
C
DAPI
GM130
EXT1-HiBiT
Merge
WT (EXT1-HiBiT)
EXTL3-/- (EXT1-HiBiT)
D
Mander's coefficient (HiBiT / GM130)
0.0 0.5 1.0 1.5
ns
WT
EXTL3-/-
Peaeson's coefficient (HiBiT / GM130)
0.0 0.2 0.4 0.6 0.8 1.0
ns
WT
EXTL3-/-
E
DAPI
GM130
EXT2-HiBiT
Merge
WT (EXT2-HiBiT)
EXTL3-/- (EXT2-HiBiT)
F
Mander's coefficient (HiBiT / GM130)
0.0 0.5 1.0 1.5
ns
WT
EXTL3-/-
Peaeson's coefficient (HiBiT / GM130)
0.0 0.5 1.0 1.5
ns
WT
EXTL3-/-
G
DAPI
GM130
EXTL3
Merge
WT
EXT1-/-
EXT2-/-
H
Mander's coefficient (EXTL3 / GM130)
0.0 0.2 0.4 0.6 0.8
ns
ns
ns
WT
EXT1-/-
EXT2-/-
Peaeson's coefficient (EXTL3 / GM130)
0.0 0.2 0.4 0.6
ns
ns
ns
WT
EXT1-/-
EXT2-/-

**Supplementary Figure S5. EXT2 protein quantification and subcellular localization of EXT1-HiBiT, EXT2-HiBiT, and EXTL3 in TC28a2 cells.** (**A**) Immunoblot and quantification of EXT2 in untagged TC28a2 wild-type and $EXTL3^{-/-}$ cells (n = 3 biological replicates). (**B**) Immunoblot and quantification of EXT2 protein levels in untagged TC28a2 wild-type, $EXTL3^{-/-}$, and full length EXTL3 transfected $EXTL3^{-/-}$ cells (n = 3 biological replicates). (**C**) Representative confocal microscopy images showing EXT1-HiBiT and GM130 localization in TC28a2 EXT1-HiBiT wild-type and $EXTL3^{-/-}$ cells. The scale bar represents 20 µm. (**D**) Quantification of Manders' and Pearson's correlation coefficients for HiBiT and GM130 in TC28a2 EXT1-HiBiT wild-type and $EXTL3^{-/-}$ cells. (**E**) Representative confocal microscopy images showing EXT2-HiBiT and GM130 localization in TC28a2 EXT2-HiBiT wild-type and $EXTL3^{-/-}$ cells. The scale bar represents 20 µm. (**F**) Quantification of Manders' and Pearson's correlation coefficients for HiBiT and GM130 in TC28a2 EXT2-HiBiT wild-type and $EXTL3^{-/-}$ cells. (**G**) Representative confocal microscopy images showing EXTL3 and GM130 localization in TC28a2 wild-type, $EXT1^{-/-}$, and $EXT2^{-/-}$ cells. (**H**) Quantification of Manders' and Pearson's correlation coefficients for EXTL3 and GM130 in TC28a2 wild-type, $EXT1^{-/-}$, and $EXT2^{-/-}$ cells. Data are shown as mean ± SD (n = 9 images from three independent biological replicates). p-values were determined by one-way ANOVA (A-B), with *** $p < 0.001$, * $p < 0.05$.

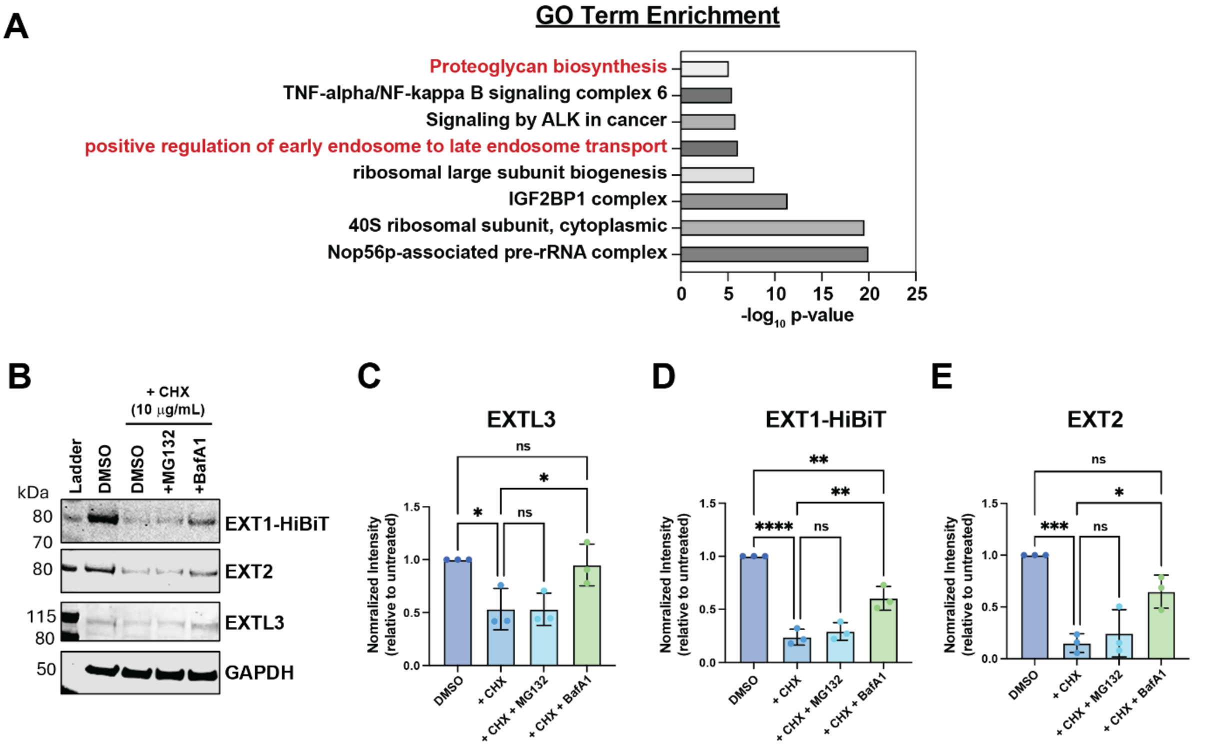


**Supplementary Figure S6. EXT1, EXT2, and EXTL3 are degraded via the endo-lysosomal pathway.** (**A**) Gene ontology enrichment analysis of the EXTL3 interactome results, showing the top eight significantly enriched GO terms ranked by $-log_{10}$ p-value (*SI Appendix*, Suppl. Table 4). Terms relevant to *proteoglycan biosynthesis* and *endosomal transport* are highlighted in red. Protein lists are defined by fold change $\geq 5$ and $p \leq 0.05$ by multiple t-tests. (**B-E**) EXT1-HiBiT cells were treated for 24h with DMSO, cycloheximide (CHX, 10 µg/mL) alone, CHX with the proteasome inhibitor MG132 (2.5 µM), or CHX with the lysosomal inhibitor bafilomycin A1 (0.25 µM). Representative immunoblots (**B**) and quantification of EXT1-HiBiT (**C**), EXT2 (**D**), and EXTL3 (**E**), normalized to GAPDH and expressed relative to DMSO. Data are mean ± SD from $n \geq 3$ independent experiments. Statistical tests are shown as ns, not significant; *$p < 0.05$; **$p < 0.01$; ***$p < 0.001$; ****$p < 0.0001$.

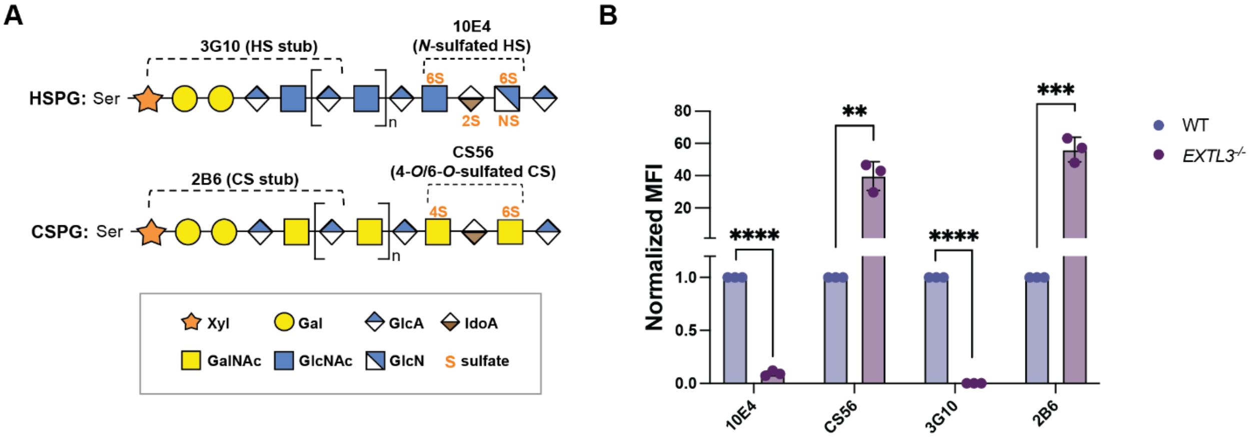


**Supplementary Figure S7. Loss of EXTL3 reduces HS assembly and increases CS biosynthesis.** (**A**) Schematic of HS and CS/DS chains indicating the epitopes recognized by each respective antibody: 3G10 (HS stub, neoepitope exposed by heparinase digestion), 10E4 (*N*-sulfated HS chains), 2B6 (CS stub, neoepitope exposed by chondroitinase ABC digestion), and CS-56 (4-*O*- and 6-*O*-sulfated CS chains). (**B**) Flow cytometry analysis of cell surface antibody binding to GAG epitopes on TC28a2 wild-type and $EXTL3^{-/-}$ cells. Data are shown as mean ± SD from $n \geq 3$ independent experiments. Statistical tests are shown as ns, not significant; $*p < 0.05$; $**p < 0.01$; $***p < 0.001$; $****p < 0.0001$.

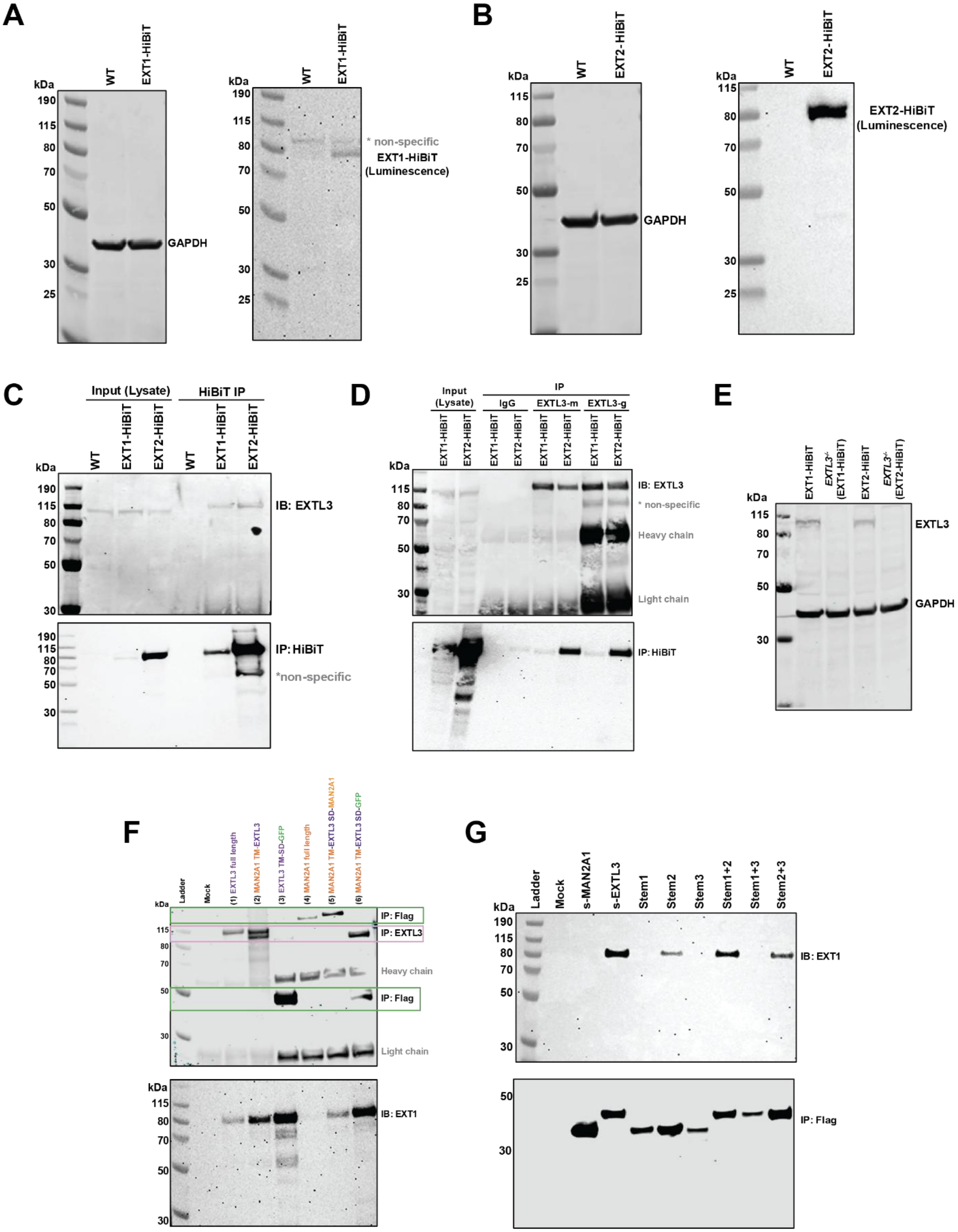


**Supplementary Figure S8. Uncropped western blot source data.** Source data for Fig. 1D (**A**), Fig. 1E (**B**), Fig. 2A (**C**), Fig. 2B (**D**), Fig. 2C and 2F (**E**), Fig. 3B (**F**), and Fig. 3D (**G**).

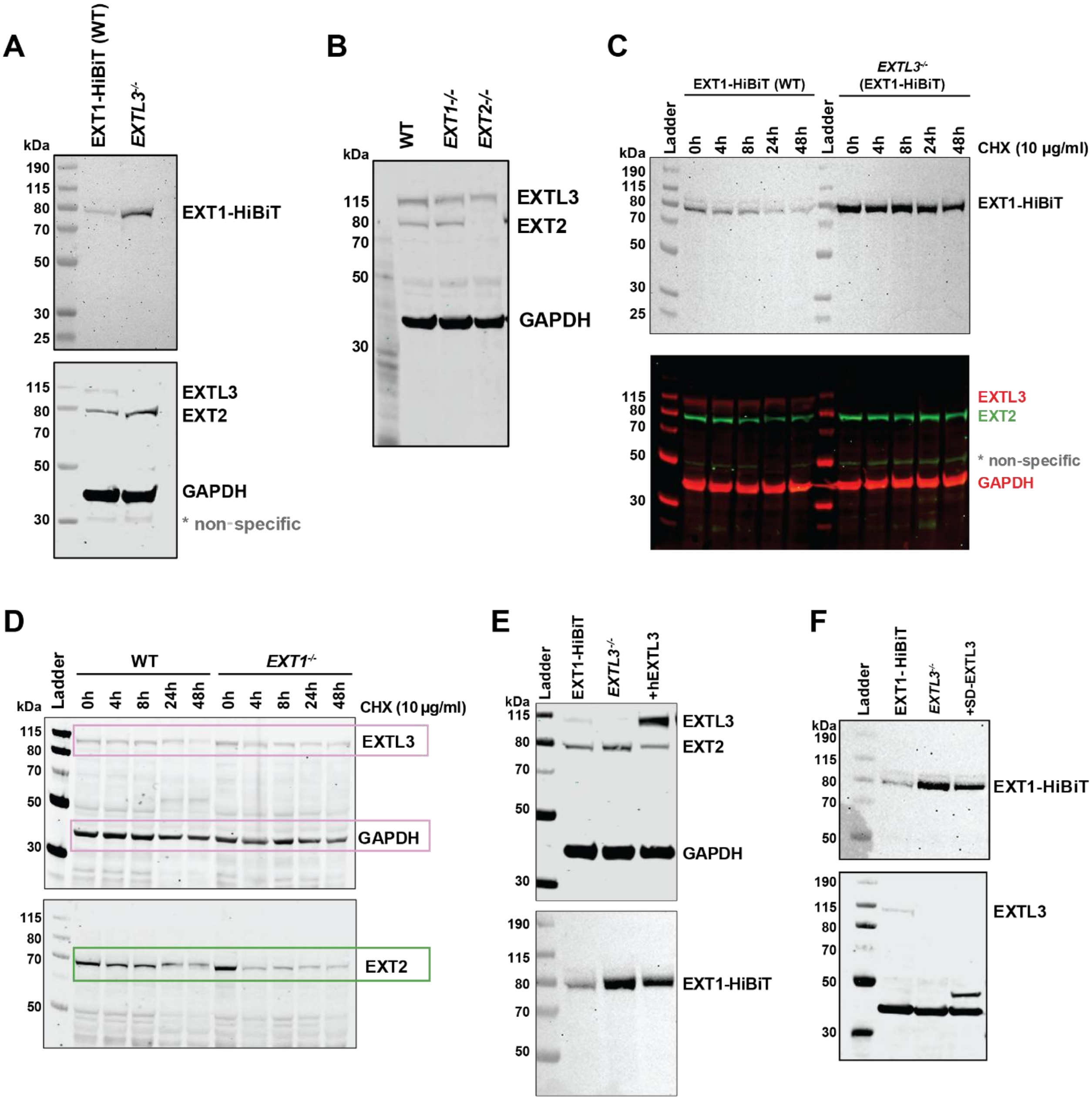


**Supplementary Figure S9. Uncropped western blot source data.** Source data for Fig. 4A (**A**), Fig. 4B (**B**), Fig. 4C (**C**), Fig. 4F (**D**), Fig. 4I (**E**), and Fig. 4J (**F**).

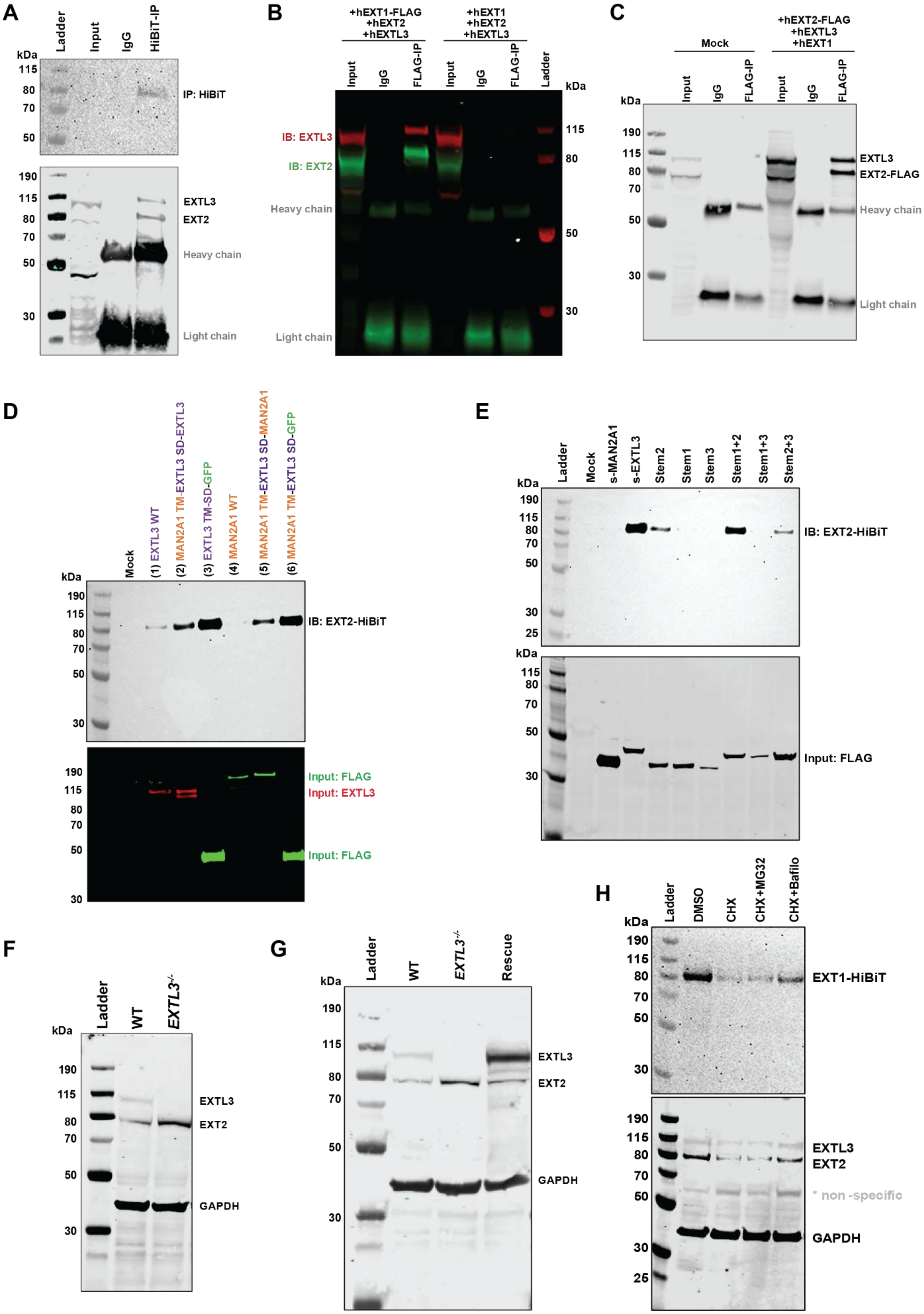

A
kDa
Ladder
Input
IgG
HiBiT-IP
115
80
70
50
IP: HiBiT
190
115
80
70
50
30
EXTL3
EXT2
Heavy chain
Light chain

B
+hEXT1-FLAG
+hEXT2
+hEXTL3
+hEXT1
+hEXT2
+hEXTL3
Input
IgG
FLAG-IP
Input
IgG
FLAG-IP
Ladder
kDa
115
80
50
30
IB: EXTL3
IB: EXT2
Heavy chain
Light chain

C
Mock
+hEXT2-FLAG
+hEXTL3
+hEXT1
kDa
Input
IgG
FLAG-IP
Input
IgG
FLAG-IP
190
115
80
70
50
30
EXTL3
EXT2-FLAG
Heavy chain
Light chain

D
kDa
Mock
(1) EXTL3 WT
(2) MAN2A1 TM-EXTL3 SD-EXTL3
(3) EXTL3 TM-SD-GFP
(4) MAN2A1 WT
(5) MAN2A1 TM-EXTL3 SD-MAN2A1
(6) MAN2A1 TM-EXTL3 SD-GFP
190
115
80
70
50
30
IB: EXT2-HiBiT
190
115
80
70
50
30
Input: FLAG
Input: EXTL3
Input: FLAG

E
kDa
Ladder
Mock
s-MAN2A1
s-EXTL3
Stem2
Stem1
Stem3
Stem1+2
Stem1+3
Stem2+3
190
115
80
70
50
30
25
IB: EXT2-HiBiT
kDa
115
80
70
50
30
Input: FLAG

F
kDa
Ladder
WT
$EXTL3^{-/-}$
190
115
80
70
50
30
EXTL3
EXT2
GAPDH

G
kDa
Ladder
WT
$EXTL3^{-/-}$
Rescue
190
115
80
70
50
30
EXTL3
EXT2
GAPDH

H
kDa
Ladder
DMSO
CHX
CHX+MG32
CHX+Bafilo
190
115
80
70
50
30
EXT1-HiBiT
190
115
80
70
50
30
25
EXTL3
EXT2
* non-specific
GAPDH

**Supplementary Figure S10. Uncropped western blot source data.** Source data for Suppl. Fig. S2C (**A**), Suppl. Fig. S2D (**B**), Suppl. Fig. S2E (**C**), Suppl. Fig. S4B (**D**), Suppl. Fig. S4C (**E**), Suppl. Fig. S5A (**F**), Suppl. Fig. S5B (**G**), and Suppl. Fig. S6B (**H**).
